# Engineering Family-Specific scFv Inhibitors for Hot-Start Regulation of Family A and B DNA Polymerases

**DOI:** 10.64898/2026.12.03.771190

**Authors:** Aishwarya Venkatramani, Mathis Leroi, Samir Hamaia, Antony P Jackson, Jenny Molloy

## Abstract

Premature DNA polymerase activity during reaction setup can generate nonspecific amplification products, motivating the development of hot-start strategies that suppress enzyme activity before thermal activation. However, many existing approaches are polymerase-specific, limiting their applicability across different enzymes. Here, we developed a conserved-epitope-guided phage-display approach to identify recombinant single-chain variable fragments (scFvs) targeting Family A and Family B DNA polymerases. Twelve scFvs selected against conserved catalytic-motif peptides were characterised for binding, inhibition and thermal behaviour across seven polymerases. All selected scFvs recognised the tested enzymes within their respective families, although inhibitory efficacy varied between individual scFv–polymerase combinations. Functional screening identified distinct lead inhibitors, with suppression reaching 92% for Taq, 83% for Bst and 74% for DeepVent™. Importantly, apparent binding affinity did not reliably predict inhibitory efficacy. Following thermal cycling, scFv-treated Taq and DeepVent™ recovered amplification activity, with DeepVent™ showing promising improvements in template-dependent amplification behaviour and product melting characteristics. NanoDSF further revealed pair-dependent changes in apparent thermal transitions. Together, these findings demonstrate a modular strategy for discovering family-spanning binders and selecting enzyme-specific inhibitors, providing a foundation for developing accessible, recombinant hot-start reagents.

## Introduction

Nucleic acid amplification tests (NAATs) are the analytical foundation of modern infectious-disease diagnostics, genomics, and pathogen surveillance. The polymerase chain reaction (PCR) remains the reference standard, but its dependence on thermal cyclers, stable power, and trained personnel limits deployment in resource-constrained settings where diagnostic need is often greatest (Srivastava and Prasad, 2023). Isothermal methods, including loop-mediated isothermal amplification (LAMP) and rolling-circle and multiple-displacement amplification (RCA/MDA), were developed to meet point-of-care requirements by amplifying at a single temperature, and are increasingly deployed for decentralised testing (Notomi et al., 2000; Srivastava and Prasad, 2023). These NAAT formats rely on a small set of DNA polymerases drawing from both major sequence Families A and B. From Family A, *Thermus aquaticus* DNA polymerase (Taq) and its truncated derivative KlenTaq1 (Barnes, 1992) are commonly used for thermal-cycling PCR, while the strand-displacing large fragments of *Geobacillus stearothermophilu*s (Bst) DNA Poymerase (Aliotta et al., 1996) and *Bacillus subtilis* (Bsu) DNA polymerase (Okazaki and Kornberg, 1964; Piepenburg et al., 2006) support isothermal and displacement-based amplification such as LAMP and RPA, respectively. From Family B, the high-fidelity enzymes KOD and DeepVent™ ( Nishioka et al., 2001, Takagi et al., 1997; Cline et al., 1996) are used for proofreading and long-range PCR, and the highly processive phi29 strand-displacing enzyme is used for isothermal Rolling Circle Amplification (RCA) and Multiple Displacement Amplification (MDA) and enables whole-genome amplification from trace clinical material (Dean et al., 2002).

At ambient temperatures, even hyperthermophilic DNA polymerases retain residual activity and can extend non-specifically annealed primers during NAAT reaction setup, generating mispriming artefacts and primer-dimers that compete with the intended target, raise cycle-threshold (Ct) values, and increase false-positive rates (Chou et al., 1992). Isothermal amplification also faces these challenges which can be exacerbated due to use of mesophilic enzymes with higher activity at ambient temperature and loss of primer-binding stringency at lower or constant temperatures (Srivastava and Prasad, 2023).

Several strategies have been developed to suppress premature DNA polymerase activity during reaction setup, including chemical modification, antibody- and aptamer-mediated inhibition, and genetically encoded temperature-responsive systems. These approaches differ in their mechanisms of inhibition, activation requirements, scalability, and applicability across polymerases (Table 1).

**Table 1.** Comparison of hot-start strategies for DNA polymerases.

| **Approach** | **Inhibition** | **Activation** | **Main limitation** | **References** |
|---|---|---|---|---|
| Chemical modification | Reversible enzyme modification | Heating, often 95 °C | Long activation; variable recovery | Moretti et al., 1998 |
| Monoclonal antibodies | Antibody binding blocks activity | Heat-induced release or denaturation | Production cost; variable specificity | Sharkey et al., 1994; Kellogg et al., 1994 |
| DNA aptamers | DNA binding blocks activity | Heat-induced loss of binding | Variable enzyme coverage | Dang and Jayasena, 1996; Lin and Jayasena, 1997 |
| Cold-sensitive mutants | Reduced activity at low temperatures | Higher reaction temperature | Requires enzyme engineering | Kermekchiev et al., 2003 |
| Intein-based systems | Intein blocks polymerase activity | Heat-induced splicing | Requires enzyme modification | Wang et al., 2023 |
| Recombinant scFvs | Antibody fragments inhibit conserved polymerase regions | Activity recovers after heating | Clone-dependent inhibition and release | This study |

Although these strategies have improved PCR specificity, many existing approaches remain polymerase-specific or require direct modification of the enzyme. We therefore investigated whether recombinant single-chain variable fragments (scFvs) selected against conserved catalytic motifs could provide a transferable inhibition strategy across DNA polymerases within the same sequence family.

Despite these diverse approaches, complete suppression of polymerase activity before thermal activation remains a challenge. Independent evaluation of 17 commercial hot-start polymerase formulations, encompassing different inhibition mechanisms, detected evidence of premature polymerase activity in 12 formulations, highlighting the need for improved and more reliable hot-start control (Stevens et al., 2016).

Commercial hot-start formulations are available for several Family A polymerases and for KOD within Family B (Mizuguchi et al., 1999). However, sequence-defined recombinant inhibitors that can be transferred across multiple polymerases within a sequence family remain underexplored. We are not aware of established commercial hot-start formulations for phi29 or DeepVent™.

Considering the approaches available, binders are the most flexible because they are an optional addition to a master mix rather than a permanent modification to the enzyme, they tend to require gentler dissociation conditions than chemical modifications and we hypothesised that it may be possible to obtain binders against conserved epitopes within DNA polymerase families, potentially targeting multiple enzymes with a single binder. We selected single-chain variable fragments (scFvs) as our target binder format. Comprising variable heavy (VH) and light (VL) domains (Bird et al., 1988) joined by a flexible linker, scFvs condense the affinity and structural diversity of a full antibody into a compact (∼25 kDa) format that is selectable entirely in vitro by phage display (McCafferty et al., 1990; Schofield et al., 2007) and expressible in *E. coli*, eliminating animal hosts and substantially reducing production cost compared to monoclonal antibodies.

Here we describe an scFv-based hot-start platform targeting conserved, surface-exposed regions of the polymerase active site. We characterise an inhibitor panel that binds to and suppresses the activity of Taq, KlenTaq1, Bst and Bsu from Family A, and KOD, DeepVent™ and phi29 from Family B. Thermal-cycling experiments with Taq, KlenTaq1, KOD and DeepVent™ further evaluated the recovery of amplification activity after heating. We make the sequences available as open source tools to the scientific community for further development, consistent with ongoing efforts to broaden access to locally manufacturable biological reagents (Molloy et al., 2026).

## Results and Discussion

### 1. Epitope-guided phage display identifies scFvs targeting conserved polymerase motifs

Family A polymerases (Taq, KlenTaq1, Bst, Bsu) and Family B polymerases (KOD, DeepVent™, phi29) diverged early and share little overall sequence identity (Delarue et al., 1990), differing in domain architecture, fold, and thermostability mechanism in hyperthermophilic family members (Braithwaite and Ito, 1993). Family B itself is also quite divergent and crosses kingdoms e.g. phi29 is a bacteriophage-derived, protein-primed enzyme whose architecture differs substantially from the archaeal KOD and DeepVent™ (Kamtekar et al., 2004). In all seven enzymes we selected, catalysis proceeds by a two-metal-ion mechanism in which invariant aspartate residues in the palm-domain motifs A and C coordinate the divalent metal ions required for phosphodiester bond formation (Delarue et al., 1990; Steitz, 1999). These aspartates and their flanking sequence are the most strongly conserved features of otherwise divergent enzymes. An antibody fragment occupying a metal-coordinating motif should therefore block catalysis while retaining reactivity across a family.

Hence, we selected conserved epitopes computationally based on within-family amino acid identity across the panel alignments, filtered them by proximity to catalytic motifs and solvent accessibility in the folded enzyme with the intention of identifying binders that were broad and inhibitory and presented them as synthetic peptides for scFV biopanning. Panning against intact polymerases could enrich scFvs recognising diverse surface-exposed epitopes without necessarily favouring regions involved in catalysis. We therefore used conserved peptides encompassing catalytic motifs to direct selection towards potentially inhibitory epitopes shared across polymerases within each family (Even-Desrumeaux et al., 2014).

For Family A we selected Motif A, containing the catalytic aspartate equivalent to Taq Asp610; for Family B, we selected Motif C, the Asp-Thr-Asp tripeptide corresponding to Asp540 and Asp542 in KOD (Figure 1A, B). Relative solvent accessibility was calculated from PDB 1TAQ and 4K8Z, normalised to Tien et al. (2013) reference values, and exceeded 20% across both motifs. In both structures the motif sits at the palm-domain surface with the catalytic aspartates oriented toward the solvent (Figures S2 and S3). The selected sequences were Peptide A (LLVALDYSQIELRVLAHLSGDENLIRVFQEG) and Peptide B (IEEKYGFKVIYSDTDGFFATIPG). The two peptides are conserved across their own family but share no sequence similarity, minimising the probability of scFV cross-family binding..

**Figure 1.**
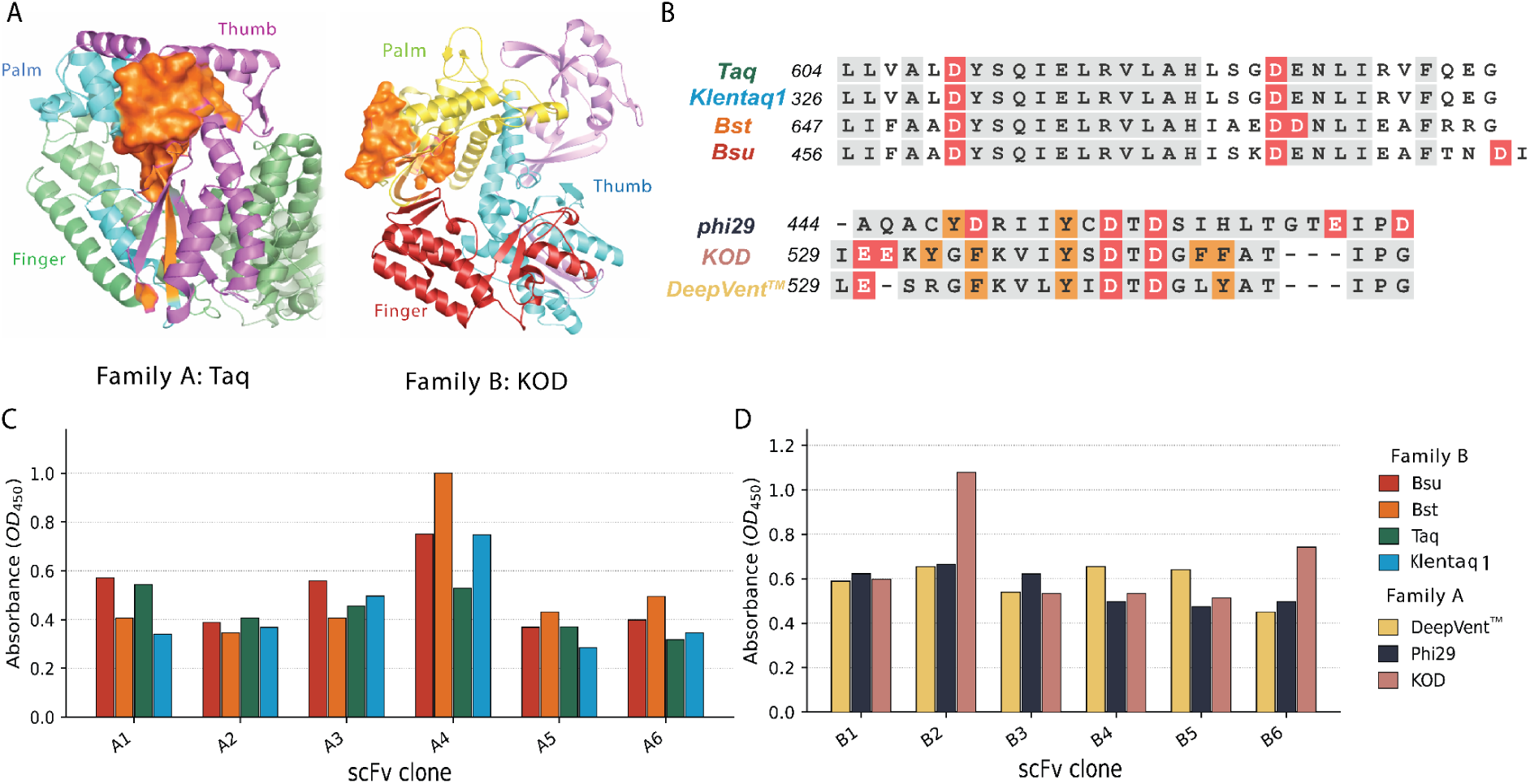
Epitope selection and scFv identification. **(A)** Structural schematics of Family A (Taq, PDB: 1TAQ) and Family B (KOD, PDB: 4K8Z) polymerases with Peptide A and B epitope regions highlighted in orange and subdomains colour-coded as labelled **(B)** Multiple sequence alignment of Motif A across Family A polymerases (Taq residues 604–635, KlenTaq1 residues 326–357, Bst residues 647–678, Bsu residues 456–487) and Motif C across Family B polymerases (phi29 residues 444–468, KOD residues 529–551, DeepVent™ residues 529–551). Invariant catalytic aspartate residues are highlighted in red; conserved positions in grey. The Asp-Thr-Asp (DTD) tripeptide in Family B and the equivalent Asp610 region in Family A are the primary metal-coordinating residues targeted by biopanning. **(C)** OD₄₅₀ values for purified Family A scFv clones (A1–A6) tested by direct ELISA against immobilised Family A polymerases (Bsu, red; Bst, orange; Taq, green; KlenTaq1, blue). All six clones show binding above background across all four Family A enzymes. **(D)** OD₄₅₀ values for purified Family B scFv clones (B1–B6) tested against immobilised Family B polymerases (DeepVent™, gold; phi29, dark navy; KOD, pink-red). Note: Residue numbering follows the Open Enzyme Collection reference sequences (Reclone, n.d.)

Biopanning was performed against each biotinylated peptide useing a naïve phage-displayed scFv library with 10^14^ independent clones; workflow in Figure S1). Sequencing of ELISA-positive clones confirmed intact VH–linker–VL architecture and yielded 21 scFvs against Peptide A and 16 against Peptide B, of which six best candidates per family were advanced to recombinant expression and purification.

Purified scFvs were then tested against folded enzymes to ensure recognition of the native protein. Clones A1–A6 bound all four Family A enzymes and clones B1–B6 all three Family B enzymes, as measured by direct ELISA. A4 gave the strongest Family A signal against Bst, Bsu and KlenTaq1, and B2 the strongest Family B signal against DeepVent*™*, Phi29, KOD (Figure 1C, D). Cross-reactivity ELISA confirmed strict family-level specificity as expected given the lack of epitope sequence overlap: Family A scFvs showed no binding to Family B polymerases and vice versa, with all cross-family OD₄₅₀ values indistinguishable from background.

### 2. scFv binding to folded polymerases is epitope-directed

All twelve lead clones (A1-A6, B1-B6) were expressed in the *E. coli* periplasm^1^ as single species of the expected size (∼29–31 kDa, Figure 2A,C), with minor lower molecular-weight species visible in some Family B preparations.

**Figure 2.**
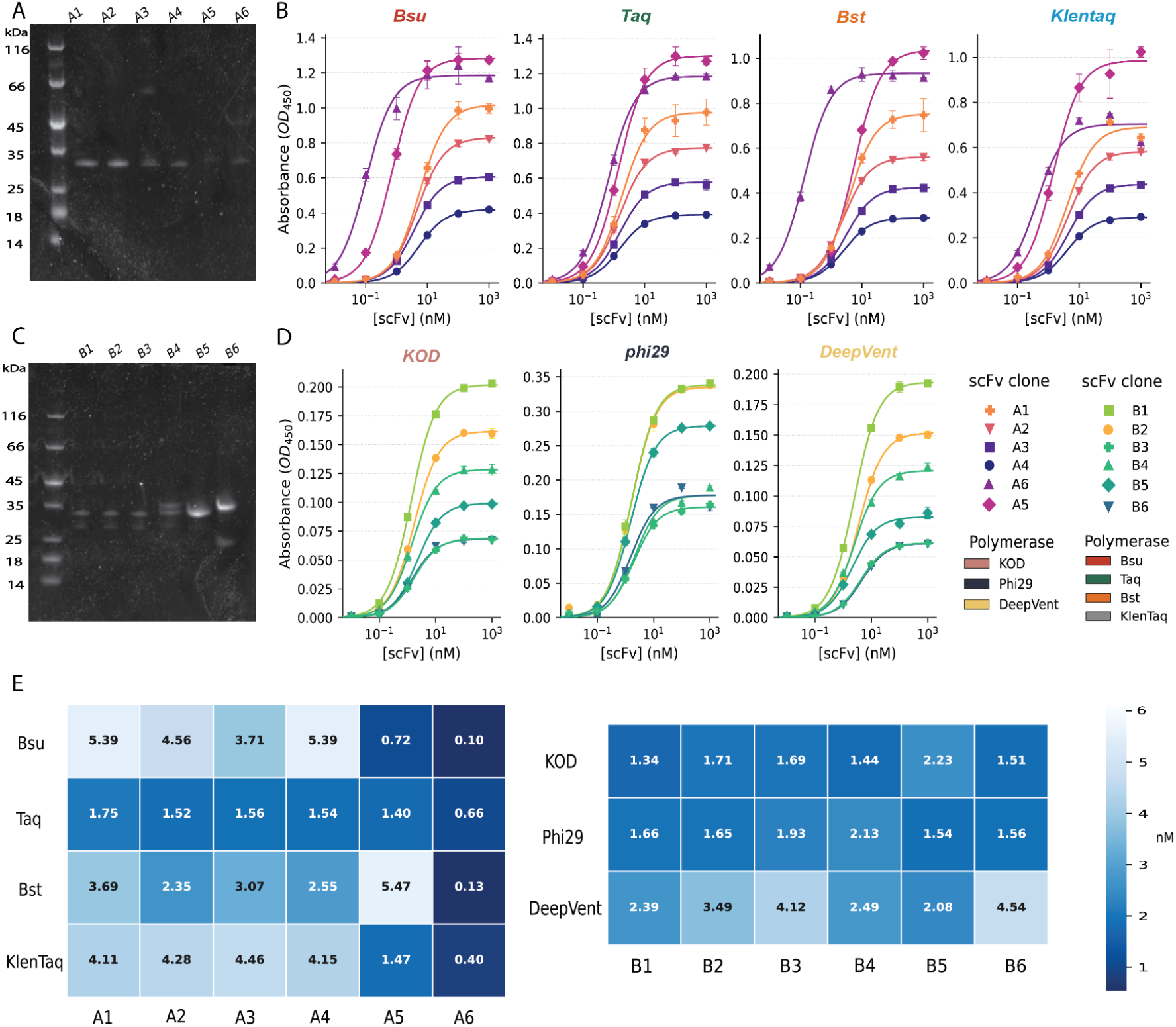
Expression, purification, and affinity characterisation of lead scFvs. **(A)** SDS-PAGE of purified Family A scFvs (A1–A6) following Ni-NTA affinity chromatography and PBS buffer exchange. All six constructs migrate as a single band between the 25 and 35 kDa markers (∼29–31 kDa), confirming correct molecular weight and high purity. **(B)** Saturation binding curves (OD_450_ vs [scFv] nM, log scale) for Family A scFvs (A1–A6, colour-coded) against immobilised Bsu, Taq, Bst, and KlenTaq1. Lines show single-site saturation isotherm fits for a single experiment; error bars represent SEM of triplicate wells. **(C)** SDS-PAGE of purified Family B scFvs (B1–B6) as in panel A. All constructs were confirmed at ∼29–31 kDa as a main band and with minor lower molecular-weight species visible in some Family B preparations. **(D)** Saturation binding curves for Family B scFvs (B1–B6) against immobilised KOD, phi29, and DeepVent™. Note the compressed y-axis scale (∼0.20–0.35 OD_450_) relative to panel B (∼1.4 OD_450_), reflecting lower coating efficiency of Family B polymerases at 5 µg/mL. This does not affect apparent K_D_, which is determined by the position of the curve rather than its amplitude. Lines show single-site saturation isotherm fits for a single independent experiment; error bars represent SEM of triplicate wells. **(E)** Apparent K_D_ heatmaps (nM) derived from the saturation curves in panels B and D. Left: Family A scFvs against Bsu, Taq, Bst, and KlenTaq1. Right: Family B scFvs against KOD, phi29, and DeepVent™. Both matrices use a linear color scale (1–6 nM); dark blue indicates tight binding (low K_D_), and white indicates weaker binding. A6 is uniformly the tightest Family A binder; Family B affinities are distributed evenly across the 1–5 nM range. Full apparent K_D_ ± 95% CI values are in Table S1.

Binding of each purified scFv to commercial polymerase preparations adsorbed directly to the plate was assessed by direct ELISA across a concentration series spanning 0.005–2,000 nM to ensure saturation (Figure 2C, D). All six Family A scFvs (A1–A6) produced concentration-dependent binding curves against all four Family A polymerases (Taq, KlenTaq1, Bst and Bsu), and all six Family B scFvs (B1–B6) showed concentration-dependent binding against KOD, phi29 and DeepVent™.

Apparent K_D_ values were derived by fitting each concentration–response curve to a single-site saturation isotherm, y = (B_max_ × [scFv]) / (K_D_ + [scFv]) (Figure 2E; Tables S1a and S1b). Given the polymerase coating concentration used (5 µg/mL), the free-ligand approximation may not strictly hold for the tightest-binding clones, so apparent K_D_ values are upper bounds on true solution-phase affinity (Jarmoskaite et al., 2020). The relative ranking of apparent K_D_ within each family is therefore more informative than the absolute estimates.

Apparent K_D_ of Family A scFvs spanned 0.10–5.47 nM (Table S1a). Clones A1–A4 bound all four enzymes with comparable affinities in the low-nanomolar range, consistently showing highest affinity to Taq (K_D_ 1.52–1.75 nM) and lowest to Bsu (3.71–5.39 nM). A5 showed a distinct cross-enzyme affinity profile, binding most tightly to Bsu (0.72 nM) and most weakly to Bst (5.47 nM). A6 had higher affinity than the rest of the panel by roughly an order of magnitude, reaching sub-nanomolar apparent K_D_ against all four enzymes (0.10–0.66 nM). These values sit at the resolution limit of ELISA-derived apparent K_D_ under depletion conditions and will require confirmation by a solution-phase method. The observed variation across A1-A6 suggests that individual scFvs engage the conserved Motif A region with different interaction geometries and are sensitive to local structural context.

Comparison of Taq with KlenTaq1 revealed clone-dependent differences in apparent affinity. The enzyme used in this study was Hemo KlenTaq (NEB M0332S), an N-terminally truncated Taq variant containing three additional internal mutations, and is denoted KlenTaq1 throughout the figures and tables. Clones A2–A4 showed 2.7–2.9-fold weaker apparent binding compared with Taq, whereas A5 and A6 showed smaller differences. These observations suggest that differences in enzyme structure or epitope presentation may influence scFv binding.

Family B apparent affinities were comparatively uniform across all eighteen clone–enzyme combinations, spanning 1.34 nM (B1-KOD) to 4.54 nM (B6-DeepVent) (Table S1b). Despite substantial architectural divergence between the three Family members, particularly phi29, all interactions remained within an approximately three-fold range, consistent with cross-family conservation of an accessible Motif C.

### 3. scFv binding suppresses polymerase activity under isothermal conditions

To test whether epitope binding translates into catalytic inhibition, all twelve scFvs were screened against their cognate polymerases at 40 °C in a real-time assay monitoring double-stranded DNA (dsDNA) synthesis with EvaGreen dye (Seville et al., 1996; Driscoll et al., 2014; Venkatramani et al., 2026). Endpoint suppression was calculated against a no-scFv positive control after NTC subtraction (Figure S4; Table S2).

Inhibition was strongly scFV clone-dependent within Family A (Figure 3A,C). Taq was the most sensitive enzyme, with A2 producing 92% endpoint suppression of dsDNA synthesis, A4 78% and A1 71%, while A3 was largely ineffective, suppressing dsDNA synthesis by only 20%. Bst showed the most pronounced clone-specific divergence: A5 suppressed dsDNA synthesis by 83% whereas A3, A4 and A6 resulted in only 8–14% suppression. The rapid kinetics of Bst amplification, which plateaus within ∼70 s in the positive control, make this a stringent test of suppression as all reactions would otherwise be expected to rapidly reach completion. Bsu and KlenTaq1 had relatively uniform but only partial suppression of dsDNA synthesis across all six scFV clones (21–32% and 37–54% respectively).

**Figure 3.**
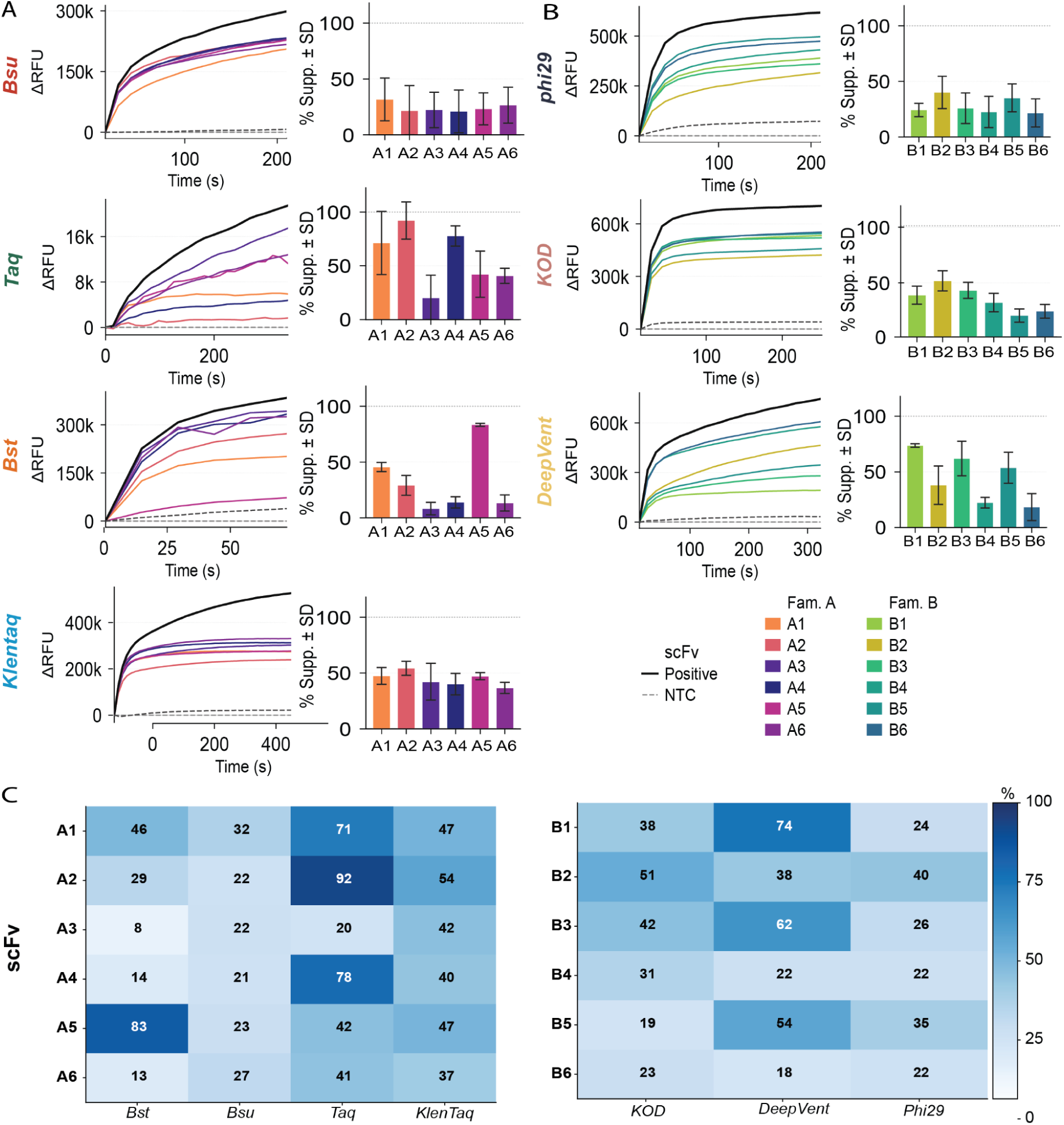
scFv binding suppresses polymerase activity under isothermal conditions in a clone- and family-specific manner. Lead scFv clones were pre-incubated with their cognate polymerases and assayed by real-time fluorescence amplification using EvaGreen intercalating dye; endpoint suppression was calculated relative to a no-scFv positive control after NTC subtraction. **(A)** NTC-subtracted fluorescence traces for the four Family A polymerases (Bsu, Taq, Bst, KlenTaq) tested against all six Family A clones (A1–A6), color-coded, each compared to the no-scFv positive control (black). Traces represent the mean of triplicate reactions (n = 3). Adjacent bar charts show endpoint percentage suppression relative to the no-scFv positive control following NTC subtraction. Numerical values and associated variability are provided in Table S2. **(B)** NTC-subtracted fluorescence traces for the three Family B polymerases (KOD, phi29, DeepVent™) tested against all six Family B clones (B1–B6), color-coded, each compared to the no-scFv positive control (black). Traces represent the mean of triplicate reactions (Table S2). **(C)** Heatmap of endpoint percentage suppression for all clone–polymerase pairs, with Family A clones (A1–A6) against Bsu, Taq, Bst, and KlenTaq (left) and Family B clones (B1–B6) against KOD, DeepVent™, and phi29 (right). Color scale runs from low (pale) to high (dark) suppression; values range from 8% to 92%. Full numerical values are given in Table S2 (Family A, S2a; Family B, S2b). Cross-family ELISA showed no detectable binding, although non-cognate scFvs produced variable effects on polymerase activity, including substantial suppression in some cases (Figure S5; Table S3). At higher scFv concentrations, increased fluorescence was also observed, potentially reflecting nonspecific or crowding-related effects. Endpoint suppression demonstrates that the selected scFvs inhibit polymerase activity, while hot-start function additionally requires recovery upon heating. We therefore prioritised thermostable PCR polymerases Taq, KlenTaq1, KOD and DeepVent™, whose reaction workflows include high-temperature denaturation steps that could relieve scFv-mediated inhibition. The free scFvs exhibited apparent thermal transitions at approximately 55–63 °C (Table S7), consistent with heating potentially disrupting the inhibitory interaction. Bst, Bsu and phi29 were not evaluated for thermal recovery under their standard isothermal reaction conditions.

Family B scFvs likewise produced clone-dependent inhibition (Figure 3B,C; Table S2b), though the response was distributed more evenly. DeepVent™ was most inhibited, with B1 suppressing dsDNA synthesis by 74% and B3 by 62%; KOD (maximum suppression: B2 51%) and phi29 (maximum suppression: B2 40%) showed only partial inhibition overall and the weakest scFV-enzyme pairings resulted in only 18–22% suppression. As per the results from Family A, recognition of a conserved catalytic epitope with a family does not result in equivalent inhibition across scFV clones.

Binding strength measured by apparent K_D_ did not reliably predict inhibitory function. A2 combined low-nanomolar affinity with the strongest inhibition of both Taq and KlenTaq1 but A6 bound all four Family A polymerases most tightly, with sub-nanomolar apparent K_D_ values of 0.10–0.66 nM yet produced only modest dsDNA synthesis suppression across the same enzyme panel. Conversely, A5 had the weakest affinity for Bst among the Family A scFV clones (5.47 nM) but was its strongest inhibitor in the functional assays.,. A similar pattern was evident within Family B, where affinities occupied a narrow range across all scFV-enzyme pairings but B1 and B3 were substantially more inhibitory toward DeepVent™ than clones with comparable apparent K_D_. Inhibitory efficacy therefore depends on how an individual scFv engages the catalytic-site epitope and obstructs turnover, not on the magnitude of binding affinity.

### 4. scFv-treated polymerases recover amplification during thermal cycling

Thermal recovery of DNA polymerase function was assessed using amplification of the CDC SARS-CoV-2 N1 target across a four-point ten-fold dilution series from 200,000 to 200 copies per reaction (Figure 4; Table S4). Wang *et al*. previously used the same CDC N1 primer set to compare thermally activated and uninhibited Taq polymerases, showing that effective hot-start control preserved low-copy amplification specificity, whereas Taq alone generated heterogeneous products and primer-dimer amplification. Thus, the N1 assay provides an established context in which both quantitative amplification and product specificity are sensitive to hot-start performance.

**Figure 4:**
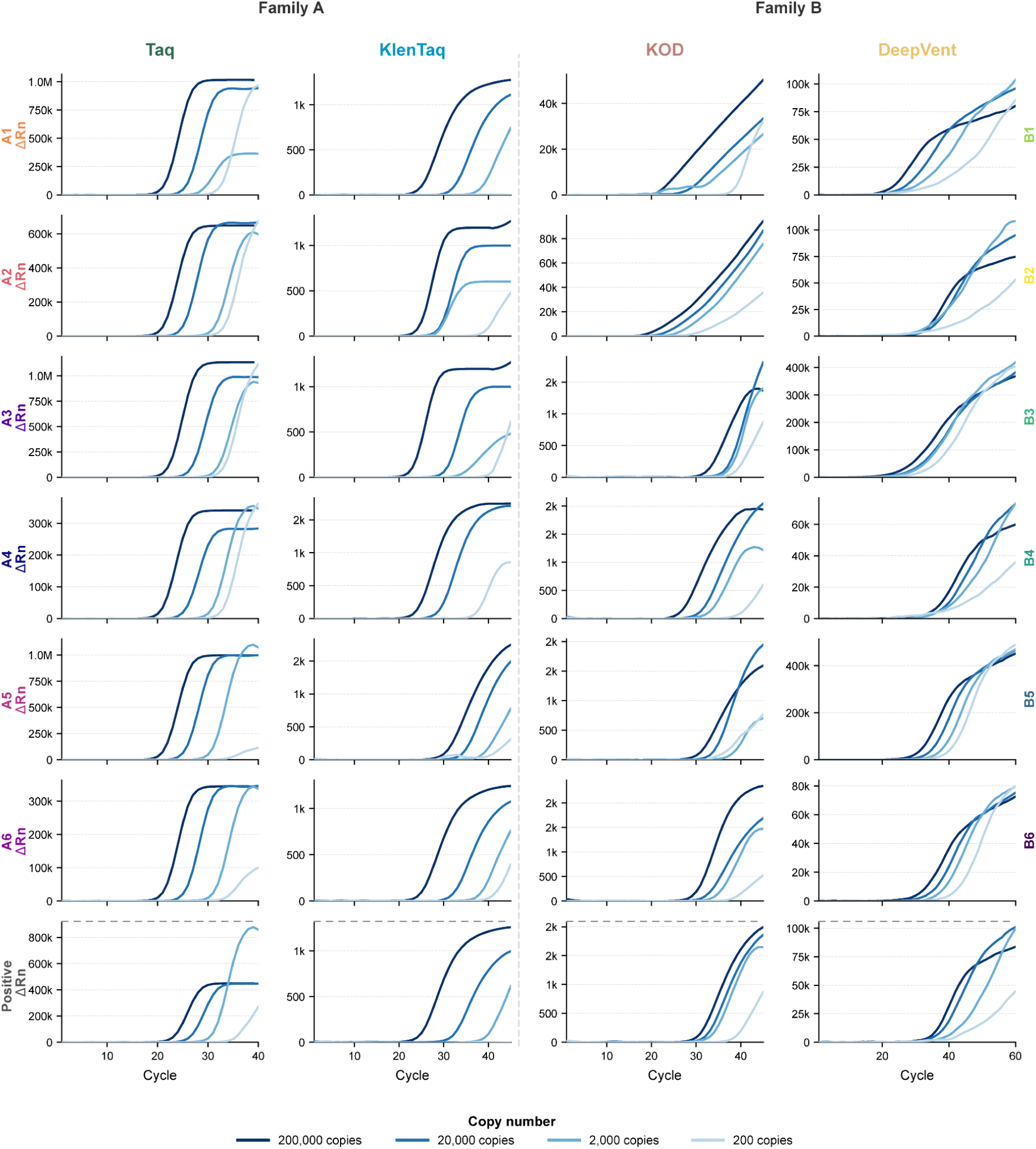
Thermal recovery of scFv-inhibited DNA polymerases during qPCR. Taq, KlenTaq1, KOD, and DeepVent™ were pre-incubated with their cognate scFvs and evaluated using the CDC SARS-CoV-2 N1 assay across a four-point ten-fold template dilution series from 200,000 to 200 copies per reaction. Amplification curves show recovery of polymerase activity following thermal cycling, with no-scFv positive controls included for comparison. qPCR experiments were performed in three independent runs (N = 3), with three technical replicates per condition in each run. Figure 4 presents three representative amplification traces per condition, generally selected from a single run. Where technical artefacts affected individual traces, suitable traces from other experimental runs were used. Ct values reported in Supplementary Table S4 represent the mean of individual Ct measurements retained after quality control across all three experiments. Corresponding ΔCt values and dilution-series spans are reported in Table S5. Melt-curve analysis of the resulting products is shown in Figure S6 and Table S6.

Successful thermal release and efficient amplification should produce Ct values with approximately ten cycles separating a three-log template dilution series. We consequently considered both the Ct advantage relative to the no-scFv control (ΔCt) and the span across the dilution series (Tables S4 and S5).

Taq showed the most consistent recovery of amplification activity following thermal cycling. All six scFv-treated reactions amplified monotonically across the full dilution series, with Ct values increasing from 21.0–22.2 cycles at 200,000 copies to 32.7–33.6 cycles at 200 copies. Their three-log spans were 11.0–12.3 cycles, comparable to the 11.9-cycle span of the no-scFv control and close to the behaviour expected for efficient quantitative amplification. Importantly, A2 and A4, which suppressed Taq most strongly under isothermal conditions (92% and 78%), retained ordered amplification after cycling, demonstrating that strong low-temperature inhibition is compatible with efficient heat-triggered recovery. The ΔCt advantage was modest (+0.5 to +1.9 cycles on average), consistent with the untreated Taq reaction already behaving quantitatively; for Taq, the result can be interpreted as clean release albeit with no evidence that hot-start is increasing the efficiency of amplification.

KlenTaq1 and KOD showed less regular behaviour at the lowest template inputs. For KlenTaq1, the untreated KlenTaq1 control itself was not detected at 200 copies but some hot-start reactions were, indicating a possible benefit. scFV’s A3 and A6 remained monotonic across all four concentrations, whereas others either failed to cross threshold at 200 copies or showed low-copy inversions with at 200 copies having a higher Ct value than 2000 copies. KOD similarly showed the correct Ct value order for only a subset of clones. However, its untreated control spanned only 7.25 cycles across three logs, indicating that the reference reaction itself was not behaving quantitatively under the conditions tested (Table S4c; Table S5c). These data support temperature-dependent recovery of DNA polymerase function, but it is not possible to make any claims about a beneficial effect of scFV’s on amplification efficiency.

DeepVent™ provided the strongest results as the untreated reaction showed poor template proportionality, spanning only 6.4 cycles across three orders of magnitude, whereas B1 restored an 11.6-cycle span and crossed threshold 10.0 cycles earlier on average. B3, B5 and B6 also retained monotonic amplification across the dilution series. This was particularly notable because B1 and B3 were also among the strongest DeepVent™ inhibitors in the isothermal assay, at 74% and 62% suppression, respectively.

Melt-curve analysis independently assessed the effect of scFV’s on non-specific amplification (Table S6; Figure S6). Taq, KlenTaq1 and KOD amplicons showed a single peak with minimal change in melting temperature following scFv treatment, indicating that scFV inhibition did not introduce new products, although as the untreated controls also did not produce non-specific amplicons, no claims can be made regarding a beneficial effect. In contrast, untreated DeepVent™ produced a dominant product at 76.8 °C, whereas all six scFv-treated reactions produced products at 79.9–80.9 °C, overlapping the melting temperature of the intended N1 product observed with Taq. Thus, it appears that scFv-mediated hot-start control restored the expected product.

These experiments show that inhibition is reversible during thermal cycling in representatives of both polymerase families. Taq demonstrates uniform recovery of function without compromising quantitative amplification, while DeepVent™ shows that thermal control can rescue both template proportionality and product specificity when the untreated PCR reaction is poorly controlled. The remaining low-copy irregularities in KlenTaq1, KOD and selected DeepVent™ pairings indicate increased variability at lower template concentrations.

### 5. nanoDSF reveals scFv-dependent thermal behaviour across the seven-polymerase panel

Having established that scFv-treated polymerases could recover activity during thermal-cycling qPCR, we returned to the complete seven-polymerase panel to determine whether the interactions identified in the preceding binding and inhibition experiments were accompanied by detectable changes in protein thermal behaviour. Nano-differential scanning fluorimetry (nanoDSF) was performed to characterise apparent protein thermal transitions with the Family A polymerases Taq, KlenTaq1, Bst and Bsu and the Family B polymerases KOD, DeepVent™ and phi29. We expected scFv–polymerase interactions to alter the apparent thermal transitions relative to the isolated proteins, potentially indicating stabilisation or destabilisation of the complex. Promising cognate scFV pairs were selected based on our functional data: A2 for Taq and KlenTaq1, A5 for Bst, A6 for Bsu, B2 for KOD and phi29, and B1 for DeepVent™ (Figure 5).

**Figure 5.**
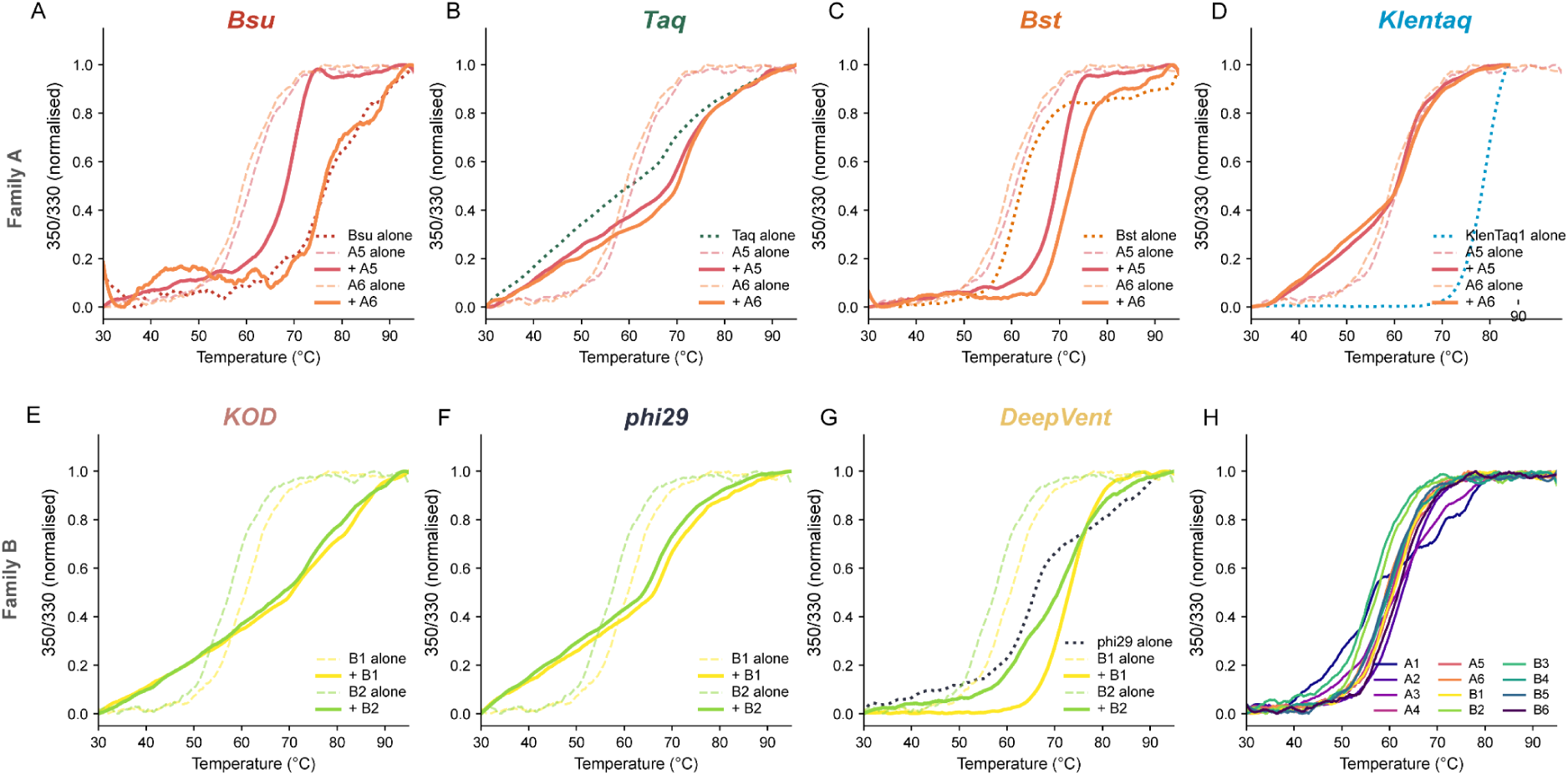
nanoDSF reveals polymerase-dependent thermal behaviour of functionally selected scFv–polymerase pairs across the seven-enzyme panel. Normalized 350/330-nm fluorescence-ratio profiles are shown for the functionally selected cognate pair for each polymerase together with the corresponding isolated scFv and, where a resolved control transition was available, the polymerase-alone profile. Pairs were selected on the basis of binding or inhibitory performance in the preceding experiments, independently of the nanoDSF result: (A) Taq–A2, (B) KlenTaq1–A2, (C) Bst–A5, (D) Bsu–A6, (E) KOD–B2, (F) DeepVent™–B1 and (G) phi29–B2. (H) Thermal profiles of the isolated scFv panel (A1–A6 and B1–B6). Solid lines indicate the scFv–polymerase sample, dashed lines the corresponding isolated scFv, and dotted lines the polymerase-alone control where a resolved transition was available. Bst–A5 showed the clearest sharp displacement, while KlenTaq1–A2 and phi29–B2 produced distinct complex-associated transitions between the free-scFv and/or enzyme-alone states. KOD–B2 and DeepVent™–B1 displayed broader apparent transitions in the absence of a separately resolved polymerase-alone event in the same temperature region, whereas Taq–A2 and Bsu–A6 overlapped substantially with intrinsic polymerase-associated thermal behaviour. Values were derived from accepted replicate measurements and are reported as mean ± SD (n = 5 unless otherwise indicated); technically aberrant traces were excluded during quality control. Complete clone-level profiles and apparent transition parameters are provided in Figure S7 and Table S7.

scFVs and enzymes were measured alone and in pairs. Measurements were performed in the corresponding isothermal-reaction buffer or, where the exact formulation did not provide sufficient fluorescence quality for reliable analysis, in closely matched general reaction-buffer conditions. This was intended to retain the physicochemical context of the functional assays as far as possible, while recognizing that intrinsic fluorescence measurements can be sensitive to protein concentration, ionic strength and buffer composition. scFV-enzyme pairs were measured in triplicate (unless otherwise noted) and, where material and signal quality permitted, with up to five traces. Clearly aberrant or technically poor traces were excluded using the same quality-control criteria across samples before calculation of representative profiles. Where only an instrument-averaged trace was available, this was used for analysis without further averaging. Complete clone-level profiles, replicate handling steps and unfolding transition assignments are provided in Figure S7 and Table S7.

scFvs unfolded at a lower temperature than most of the DNA polymerase-containing samples. Among the scFvs selected for Figure 5, the apparent transitions were 63.4 °C for A2, 60.4 °C for A5, 58.6 °C for A6, 59.9 °C for B1 and 57.2 °C for B2. Addition of polymerase shifted or otherwise altered these profiles in a strongly pair-dependent manner. Because several polymerase-containing traces were broad and did not display simple two-state unfolding, we refer to these values as apparent thermal transitions rather than strict thermodynamic melting temperatures.

Among the Family A polymerases, the clearest discrete change was observed for Bst–A5. Bst and scFV A5 alone transitioned at approximately 60.8 and 60.4 °C, respectively, whereas the combined Bst–A5 sample showed a sharp transition at approximately 70.0 °C. The transition width of the Bst–A5 profile was only 5.6 °C, making this one of the best-resolved thermal effects in the panel. KlenTaq1–A2 also showed clear separation between the scFv, the complex-associated transition and the polymerase: isolated A2 transitioned at 63.4 °C, KlenTaq1–A2 at approximately 72.7 °C, and KlenTaq1 alone at approximately 79.3 °C. In contrast, Taq–A2 produced a broad apparent transition at approximately 71.0 °C that overlapped the intrinsic Taq unfolding region (approximately 68.3 °C), preventing unambiguous assignment of the observed signal to either component. Bsu–A6 behaved similarly in that the combined sample transitioned at approximately 75.7 °C, closely matching the Bsu-alone transition at approximately 75.5 °C. The Bsu–A6 profile was therefore dominated by the polymerase-associated thermal event and did not permit a distinct scFv- or complex-associated transition to be assigned with confidence.

The high-temperature Family B polymerases provided a complementary pattern. For KOD and DeepVent™, a discrete enzyme unfolding transition was not resolved within a useful and comparable experimental temperature range due to their hyperthermostability. Nevertheless, substantial changes in the thermal behaviour of their selected scFvs were observed in the presence of polymerase. Isolated B2 transitioned at approximately 57.2 °C, whereas KOD–B2 exhibited a broad apparent transition at approximately 74.3 °C. Similarly, isolated B1 transitioned at approximately 59.9 °C, whereas DeepVent™–B1 showed an apparent transition at approximately 68.4 °C. Because an independent polymerase-alone transition was not resolved in these regions, it can be interpreted as scFv- or complex-associated thermal events rather than directly measured polymerase melting temperatures. Phi29–B2 provided a clearer enzyme-control comparison: phi29 alone transitioned at approximately 64.7 °C, isolated B2 at 57.2 °C, and the combined phi29–B2 sample at approximately 72.9 °C.

In several cases, the scFv- or complex-associated thermal event occurred below the high-temperature denaturation step used during PCR, consistent with our functional data evaluating Taq, KlenTaq1, KOD, and DeepVent™ whereby the polymerase was capable of subsequent amplification. The functional and nanoDSF data is consistent with a model in which heating disrupts the inhibitory scFv–polymerase interaction, through scFv unfolding, complex dissociation, or both, thereby permitting recovery of polymerase activity during thermal cycling. For pairs in which the thermal events overlap, such as Taq–A2, nanoDSF cannot resolve the individual components sufficiently to make the same mechanistic assignment. Overall, the pair-specific thermal changes complement the binding, inhibition, and qPCR-recovery data and provide orthogonal physical evidence consistent with formation of scFv–polymerase complexes whose thermal behaviour depends on the individual interaction.

## Conclusion

This study demonstrates that phage-display selection against conserved catalytic motifs can identify recombinant scFvs capable of recognising and inhibiting multiple DNA polymerases. Rather than developing a separate inhibitor for each enzyme, our approach exploits shared sequence features within polymerase families to generate candidate binders that can subsequently be screened for inhibitory activity against individual enzymes.

Functional screening identified distinct lead inhibitors for each polymerase. For Family A polymerases, A2 was the most effective inhibitor of Taq and KlenTaq1, suppressing polymerase activity by approximately 92% and 54%, respectively, whereas A5 provided the strongest inhibition of Bst (83%). In contrast, inhibition of Bsu was comparatively modest across the panel, indicating that further binder optimisation is required. Within Family B, B2 was the strongest inhibitor of KOD (51%) and phi29 (40%), while B1 showed the greatest inhibition of DeepVent™ (74%). Importantly, the tightest-binding scFv was not necessarily the most effective inhibitor. For example, A6 exhibited stronger apparent binding to Taq than A2 but produced substantially lower inhibition. This demonstrates that conserved-epitope selection can identify broadly reactive binders, while functional screening is necessary to determine the optimal inhibitor for each polymerase.

Although the scFvs showed family-preferential binding in ELISA, measurable inhibition by some non-cognate scFvs indicates that binding selectivity and functional specificity must be assessed independently. In thermal-cycling qPCR, scFv-treated Taq supported consistent, template-dependent amplification, while DeepVent™–B1 showed particularly promising improvements in template-dependent amplification behaviour and product melting characteristics compared with the untreated enzyme. NanoDSF measurements further revealed changes in the apparent thermal behaviour of several scFv–polymerase combinations, consistent with interactions whose stability is influenced by temperature, although the precise mechanism of inhibitor release remains unresolved. Thermal recovery was not evaluated for Bst, Bsu or phi29 under their standard isothermal operating conditions.

More broadly, the value of this approach lies in its adaptability and accessibility. Peptide-directed biopanning offers a relatively straightforward means of identifying new binders, while recombinant scFvs can be produced independently, expressed easily in *E. coli* and added to existing polymerase formulations without requiring modification of the enzymes themselves. The reported scFv sequences, selection workflow and characterisation data provide a foundation for independent evaluation, further optimisation and extension of this approach to additional polymerases.

By combining family-directed binder discovery with polymerase-specific functional screening, this work establishes a transferable framework for developing sequence-defined enzyme inhibitors. Further optimization of inhibitory potency, functional specificity and temperature-dependent release could support the development of a broader, more accessible collection of hot-start reagents for molecular biology and nucleic acid amplification applications.

## Methods and Materials

### Computational epitope design and structural analysis

Conserved, surface-accessible epitopes within Family A and Family B DNA polymerases were identified using a comparative sequence- and structure-based approach. Multiple sequence alignments were performed using the Clustal Omega v1.2.4 web server with default parameters and iterative refinement (Sievers et al., 2011). Sequences from seven polymerases were included: Thermus aquaticus Taq, KlenTaq1, Bacillus subtilis Bsu large fragment, and Geobacillus stearothermophilus Bst large fragment for Family A; and Thermococcus kodakarensis KOD, DeepVent™ DNA polymerase, and phi29 DNA polymerase for Family B.

Structural visualisation and solvent-accessibility analysis were performed in PyMOL v3.0 (Schrödinger, LLC) using the crystal structures of Taq DNA polymerase (PDB: 1TAQ) (Kim Y. et al., 1995) and KOD DNA polymerase (PDB: 4K8Z) (Bergen et al., 2013). Solvent accessibility was calculated using a 1.4 Å probe radius and normalised using residue-specific reference values (Tien et al., 2013). Conserved residues within established catalytic motifs were prioritised when they were predicted to be surface accessible. This analysis identified Peptide A (LLVALDYSQIELRVLAHLSGDENLIRVFQEG), corresponding to Taq residues 604–635 within Motif A, and Peptide B (IEEKYGFKVIYSDTDGFFATIPG), corresponding to KOD residues 529–551 within Motif C, as biopanning targets.

### scFv selection by phage display

#### Biopanning

Biotinylated Peptide A and Peptide B were synthesised with C-terminal biotinylated lysines (Alta Bioscience, UK) and reconstituted in sterile water at 1 mg mL⁻¹ and 2.5 mg mL⁻¹, respectively. To deplete streptavidin-binding phage, six glass tubes (Greiner Bio-One, Cat. No. 975502) were coated overnight at 4 °C with streptavidin (10 µg mL⁻¹ in PBS). A naïve phage-displayed human scFv library (estimated to contain ∼10^14^ distinct sequences) (Schofield et al., 2007) was blocked in 3% (w/v) Marvel milk/PBS and serially transferred through the streptavidin-coated tubes for 10 min per tube.

In parallel, 0.6 mg streptavidin-coated magnetic beads (Dynabeads™ M-280, Invitrogen, Cat. No. 11206D) per peptide were blocked in 3% milk/PBS and incubated with 10 µL peptide solution for 10 min at room temperature, then washed with PBS using a DynaMag™-2 magnetic rack (Invitrogen). Depleted phage were incubated with Peptide A-coated beads for 1 h at room temperature with rotation. Unbound phage were subsequently transferred to Peptide B-coated beads and incubated for a further 1 h. Beads were washed 10 times with 750 µL PBS followed by 10 washes with PBS containing 0.1% Tween-20. Bound phage were eluted with 500 µL trypsin solution (100 µg mL⁻¹ TPCK-trypsin, 50 mM Tris-HCl, 1 mM CaCl₂, pH 8.0) for 15 min under rotation.

Escherichia coli TG1 cells were grown in 2×TY medium (16 g tryptone, 10 g yeast extract, and 5 g NaCl per litre) at 37 °C to OD₆₀₀ ≈ 0.5. Eluted phages were used to infect 7 mL TG1 culture for 1 h at 37 °C and 100 rpm. Cells were pelleted at 3,000 rpm for 7 min, resuspended, and plated on LB agar containing ampicillin (100 µg mL⁻¹) overnight at 30 °C.

#### Helper-phage rescue and second-round selection

Colonies were scraped into freezing medium containing 2% glucose, 20% glycerol, 2×TY, and ampicillin (100 µg mL⁻¹), and diluted to OD₆₀₀ = 0.1 in 2×TY containing ampicillin (100 µg mL⁻¹) and 2% glucose. Cultures were grown to OD₆₀₀ ≈ 0.55 at 37 °C and 250 rpm. Helper phage (∼10^14^ phage mL⁻¹, 150 µL) were added and cultures incubated for 1 h 15 min at 37 °C and 90 rpm. Following centrifugation at 3,000 rpm for 7 min, pellets were resuspended in 2×TY containing ampicillin (100 µg mL⁻¹) and kanamycin (50 µg mL⁻¹) and grown overnight at 30 °C to generate enriched sublibraries. Second-round selections used the same procedure, with each sub-library screened only against its corresponding peptide. No further helper-phage rescue was performed after round two.

#### Subcloning into pSANG10-3F

Plasmid DNA from round-two TG1 pellets was purified using a NEB Miniprep kit. Each 60 µL restriction digest contained 50 µL DNA, 6 µL 10× CutSmart buffer, 2 µL NcoI-HF (New England Biolabs, Cat. No. R3193S), and 2 µL NotI-HF (New England Biolabs, Cat. No. R3189S), and was incubated overnight at 37 °C. Digested products were resolved on a 1.8% agarose gel containing ethidium bromide (175 V, 35 min), and ∼750 bp scFv-encoding bands were excised and purified using a QIAquick Gel Extraction Kit (QIAGEN, Cat. No. 28704).

Purified inserts were ligated into NcoI/NotI-digested pSANG10-3F vector (Martin et al., 2006; Addgene plasmid #39264) in a 30 µL ligation reaction containing 4 µL vector, 15 µL insert, 3 µL 10× T4 ligase buffer, 2 µL T4 DNA ligase, and nuclease-free water to volume. Ligations were incubated overnight at room temperature and transformed into E. coli BL21(DE3) (New England Biolabs, Cat. No. C2527H).

#### Primary scFv screening by ELISA

Candidate scFv clones were initially screened by ELISA for binding to their corresponding biotinylated target peptide using HRP Anti-DDDDK tag antibody [M2] (Abcam, Cat. No. ab49763) and 1-Step™ Ultra TMB-ELISA Substrate (Thermo Scientific Pierce, Cat. No. 34028). Candidate clones producing a positive-to-negative signal ratio (P/N) ≥ 1.20 against the target peptide relative to streptavidin-only negative-control wells were taken forward for validation against DNA polymerases.

Candidate clones were then evaluated for binding to commercial polymerase preparations. Family A clones were evaluated against Taq DNA Polymerase (New England Biolabs, M0267S), Hemo KlenTaq® (NEB, M0332S), Bst DNA Polymerase, Large Fragment (NEB, M0275L), and Bsu DNA Polymerase, Large Fragment (NEB, M0330S). Family B clones were evaluated against KOD DNA Polymerase (Novagen/Sigma-Aldrich/Merck, Cat. No. 71085; non-hot-start), Deep Vent® DNA Polymerase (NEB, M0258S), and phi29 DNA Polymerase (NEB, M0269S).

Because these enzymes are supplied in activity units or as a formulated master mix rather than at a defined protein concentration, coating solutions are reported as the volume of supplied stock diluted into PBS: Taq and Hemo KlenTaq®, 12 µL in 2.5 mL; Bst and Bsu, 15 µL in 2.8 mL; Deep Vent® and phi29, 8.6 µL in 1.6 mL; KOD, 250 µL in 1.35 mL. Polymerases were immobilised on MaxiSorp plates at 100 µL per well for 1 h at room temperature and blocked with 3% (w/v) milk/PBS for 30 min. Candidate scFvs were incubated with the immobilised polymerases, and bound scFv was detected using HRP-conjugated anti-FLAG antibody (Merck, A8592; 1:10,000 in 3% milk/PBS) followed by TMB development. Absorbance was measured at 450 nm following addition of stop solution. Clones producing a family-wide P/N ≥ 1.50, calculated against a mean negative-control absorbance of 0.215, were confirmed by Sanger sequencing using T7 forward primers and selected for recombinant expression.

#### Recombinant scFv expression and affinity purification

Lead scFv constructs A1–A6 and B1–B6 were expressed in E. coli BL21(DE3) using auto-induction medium following the general approach described by Studier (2005). Cultures containing kanamycin (50 µg mL⁻¹) were grown at 37 °C until OD₆₀₀ reached approximately 0.6–0.8, after which the incubation temperature was reduced to 30 °C.

Cultures were then incubated at 30 °C for 16 hrs before harvesting.

Cells were harvested by centrifugation and lysed using B-PER™ Bacterial Protein Extraction Reagent (Thermo Scientific, Cat. No. 89821). Soluble scFvs were purified by Ni-NTA affinity chromatography using 1 mL resin from the Native Purification Kit (Thermo Scientific, Cat. No. K950-01), eluted in 250 mM imidazole, and buffer exchanged into PBS using 10 kDa MWCO centrifugal filters (Millipore, Cat. No. UFC5010). Protein concentrations were determined from A₂₈₀ using the calculated molar extinction coefficient for each construct.

#### Purified scFv ELISA binding assay and apparent Kᴅ determination

Commercial polymerase preparations were immobilised at 5 µg mL⁻¹ in PBS overnight at 4 °C on MaxiSorp plates, blocked with 3% milk/PBS, and incubated with serial dilutions of purified scFv spanning 0.005–2,000 nM for 1 h at room temperature. Bound scFv was detected using HRP-conjugated anti-FLAG antibody followed by TMB substrate, and absorbance was measured at 450 nm. Each concentration point was measured in triplicate and mean ± SEM was plotted against log[scFv].

Apparent dissociation constants were determined by nonlinear least-squares regression to a single-site saturation isotherm, y = (Bmax × [scFv])/(Kᴅ + [scFv]), using scipy.optimize.curve_fit in Python 3. Errors on apparent Kᴅ values are reported as 95% confidence intervals calculated from the covariance matrix of the fitted parameters and the appropriate t-distribution critical value. Biolayer interferometry was investigated as an orthogonal validation method but yielded non-reproducible results attributable to nonspecific His-tag binding to the sensor surface; ELISA-derived values were therefore used as the primary quantitative binding measurements.

#### DNA polymerases and amplification reagents

Commercial DNA polymerases were obtained from the indicated suppliers. Taq DNA Polymerase with ThermoPol® Buffer (New England Biolabs, Cat. No. M0267S), Hemo KlenTaq® (New England Biolabs, Cat. No. M0332S), Bst DNA Polymerase, Large Fragment (New England Biolabs, Cat. No. M0275L; 8,000 U mL⁻¹), Bsu DNA Polymerase, Large Fragment (New England Biolabs, Cat. No. M0330S), Deep Vent® DNA Polymerase (New England Biolabs, Cat. No. M0258S), and phi29 DNA Polymerase (New England Biolabs, Cat. No. M0269S) were used in this study.

KOD-based experiments used unmodified, non-hot-start KOD DNA Polymerase (Novagen/Sigma-Aldrich/Merck, Cat. No. 71085; 2.5 U µL⁻¹), supplied as a standalone enzyme and combined with reaction components separately.

For fluorescence-based amplification assays, EvaGreen® Dye, 2000× in DMSO (Biotium, Cat. No. 31019) was used where indicated. For SARS-CoV-2 N1 amplification, primers and hydrolysis probes were derived from the 2019-nCoV Research Use Only qPCR assay (Integrated DNA Technologies, Product No. 10006713). The N1 oligonucleotide sequences are provided in Table S8.

#### Single-stranded DNA template generation

Single-stranded DNA template was generated by asymmetric PCR using an unequal primer ratio, based on the method of Gyllensten and Erlich (1988) and Venkatramani et al. (2026). Double-stranded template was first amplified and gel purified. Asymmetric PCR was then performed using Q5 High-Fidelity 2× Master Mix (New England Biolabs) with a 50:1 forward:reverse primer ratio (100 µM forward primer and 2 µM reverse primer). Reactions were subjected to 98 °C for 30 s followed by 80 cycles of 98 °C for 10 s, 60 °C for 20 s, and 72 °C for 30 s, with a final extension at 72 °C for 2 min. The single-stranded product was gel purified to remove residual double-stranded DNA, quantified, heated to 90 °C for 10 min, and immediately snap-cooled on ice before use to reduce secondary structure.

#### Isothermal polymerase activity assay

Isothermal polymerase activity was measured at 40 °C for 60 min using enzyme-specific reaction buffers according to the corresponding manufacturer recommendations, following the fluorescence-assay framework of Venkatramani et al. (2026). Reactions were performed in a final volume of 18 µL and contained 200 µM dNTPs, 1× EvaGreen, 50 ng ssDNA template, polymerase, and purified scFv. scFv was added at approximately 833 nM final concentration by addition of 1.5 µL of a 10 µM stock to each 18 µL reaction. Polymerase and scFv were pre-incubated for 5 min at room temperature before template addition. Fluorescence was monitored continuously at approximately 30–45 s intervals. Each scFv–polymerase combination was measured in triplicate alongside a no-scFv positive control and a no-template negative control.

Commercial polymerases were supplied and dosed in activity units rather than as molar protein concentrations. Approximate polymerase molarities were therefore estimated retrospectively from the amount of enzyme added per reaction together with available molecular-mass and specific-activity information. These estimates were used to approximate the molar excess of scFv over polymerase and are not direct measurements of protein concentration.

Polymerase amounts used in the functional assays were based on the manufacturers’ recommended reaction conditions. Final polymerase molar concentrations were estimated from the enzyme units added per reaction and the reported specific activities and molecular weights. At substantially higher scFv concentrations, an increased amplification signal was observed. These conditions were therefore considered outside the usable inhibitor range. The behaviour was consistent with a high-concentration or crowding-like artefact, although the underlying mechanism was not investigated further.

### Suppression quantification

Fluorescence traces were corrected by subtraction of the corresponding no-template control. Endpoint fluorescence was defined as the mean of the final five measurements of each NTC-subtracted trace. Percentage suppression was calculated relative to the no-scFv positive control as: suppression (%) = (1 − E◻_c_F_v_/E◻_o_◻_i_◻_ive_) × 100, where E◻_c_F_v_ is the endpoint fluorescence of the scFv-containing reaction and E◻_o_◻_i_◻_ive_ is that of the corresponding no-scFv positive control. Uncertainty was propagated from the standard deviations of triplicate endpoint measurements for the scFv-treated and positive-control conditions using: σsupp = (E◻_c_F_v_/E◻_o_◻_i_◻_ive_) × √[(σ◻_c_F_v_/E◻_c_F_v_)^2^ + (σ◻_o_◻_i_◻_ive_/E◻_o_◻_i_◻_ive_)^2^] × 100. Values are reported as mean ± propagated technical SD from triplicate reaction wells.

### Cross-reactivity assay

Cross-family specificity was evaluated by testing each polymerase against two non-cognate scFvs selected against the opposite polymerase-family epitope. Non-cognate scFvs were tested individually and in combination with the corresponding cognate scFv under the same conditions used for the primary inhibition experiments. Endpoint suppression was calculated following NTC subtraction and expressed relative to the no-scFv positive control. The same working scFv concentration of approximately 833 nM was used for the reported experiments.

### qPCR hot-start assay

Thermal recovery of scFv-inhibited polymerases was assessed using the SARS-CoV-2 nucleocapsid N1 target from the 2019-nCoV Research Use Only Kit (Integrated DNA Technologies, Coralville, IA, USA; Product No. 10006713) (CDC, 2020). The N1 forward primer, reverse primer, and hydrolysis-probe sequences are provided in Table S8.

qPCR reactions were performed in 15 µL volumes using a four-point, ten-fold dilution series of synthetic N1 template corresponding to 200,000, 20,000, 2,000, and 200 copies per reaction. Purified scFv was added at a final concentration of approximately 833 nM and pre-incubated with the corresponding polymerase before thermal cycling.

For Taq reactions, fluorescence was monitored using the N1 hydrolysis-probe readout supplied with the IDT N1 assay. For KlenTaq1, KOD, and DeepVent™ reactions assembled with individual components, amplification was monitored using EvaGreen® Dye, 2000× in DMSO (Biotium, Cat. No. 31019), used at a final concentration of 2.5×. KOD assays used the non-hot-start Novagen KOD DNA Polymerase (Cat. No. 71085), with reaction components prepared individually.

For reactions assembled from individual components, reactions contained 0.2 mM dNTPs, the appropriate manufacturer-supplied polymerase reaction buffer, N1 forward and reverse primers at 0.4 µM each, synthetic N1 template, polymerase, and scFv. A 90 °C, 10-min pre-denaturation step was included before amplification.

Polymerase-specific cycling conditions were as follows: Taq, 45 cycles of 95 °C for 15 s and 55 °C for 30 s; KlenTaq1, 45 cycles of 94 °C for 15 s, 48 °C for 25 s, and 72 °C for 25 s; KOD, 45 cycles of 95 °C for 15 s and 51 °C for 20 s; and DeepVent™, 45 cycles of 95 °C for 14 s and 55 °C for 28 s. Phi29 DNA polymerase was not evaluated by thermal-cycling qPCR.

### Ct determination

Amplification curves were smoothed using a Savitzky–Golay filter with a window length of 5 and polynomial order of 2. Ct values were determined by linear interpolation at a dynamic 10% fluorescence threshold applied independently to each amplification curve. Reactions that did not cross threshold within the analysed cycle window were reported as not detected (n.d.). Because thresholds were defined independently for each amplification curve, between-condition Ct comparisons are interpreted cautiously rather than treated as strictly equivalent measurements (Bustin et al., 2025).

### qPCR product melt-curve analysis

Melt-curve analysis was performed at high template input (2,000,000 copies per reaction) to obtain sufficient signal for product discrimination. For Taq, melt curves were obtained from a separate EvaGreen-based amplification experiment rather than from the hydrolysis-probe qPCR reactions. Following amplification, melt profiles were acquired from 60 to 95 °C with continuous fluorescence monitoring. Product melting temperatures were determined from maxima in the negative first derivative of fluorescence with respect to temperature (−dF/dT). Melt analysis at limiting template concentrations was not used for product-identity assessment because nonspecific products and primer dimers contributed disproportionately under these conditions.

### nanoDSF thermal unfolding analysis

Thermal unfolding profiles were measured using a Prometheus NT.48 nanoDSF instrument (NanoTemper Technologies, Munich, Germany). Initial measurements were performed using the same enzyme-specific reaction buffers employed in the corresponding functional amplification assays so that thermal behaviour could be assessed under conditions approximating PCR/qPCR, LAMP, or rolling-circle/strand-displacement amplification, as applicable.

In some reaction buffers, particularly those with relatively high salt content, high initial intrinsic fluorescence or poor separation of the 330- and 350-nm signals prevented reliable nanoDSF analysis. In these cases, samples were diluted with nuclease-free water while maintaining the intended protein ratio until fluorescence signals fell within a usable analytical range.

Samples (10 µL) were loaded into glass nanoDSF capillaries and heated from 20 to 90 °C at 1 °C min⁻¹. Intrinsic protein fluorescence was monitored at emission wavelengths of 330 and 350 nm, and thermal behaviour was evaluated from changes in the F350/F330 fluorescence ratio. Apparent thermal transitions were identified from the temperature-dependent fluorescence-ratio profiles and corresponding derivative behaviour.

For nanoDSF measurements, polymerases and scFvs were initially prepared at concentrations of 5 µM each (polymerase molar ratio of 1:1). Individual proteins were also measured separately under matched buffer conditions. Where necessary, samples were diluted with Milli-Q water to bring intrinsic fluorescence signals within the instrument’s optimal detection range.

Five replicate capillaries were analysed per condition where sufficient material and signal quality permitted. Technically aberrant traces were excluded prior to averaging. Because several polymerase-containing profiles were broad, multiphasic, or inconsistent with simple two-state unfolding, transition values are reported as apparent thermal transition temperatures rather than equilibrium thermodynamic melting temperatures. Values are reported as mean ± SD from accepted replicate measurements. Transition width was retained as a descriptor of transition breadth, and the number of distinguishable thermal features was recorded separately.

## Data availability

Amino-acid sequences of the scFv clones are provided in the Supplementary Information.

The experimental datasets supporting this study are available through Zenodo at https://doi.org/10.5281/zenodo.24788608.

GenBank-format sequence records for the twelve scFv clones (A1–A6 and B1–B6) are available at https://doi.org/10.5281/zenodo.24769597. The corresponding amino-acid sequences are also provided in the Supplementary Information.

## Acknowledgement

The authors thank Mujar Minette Shalo for assistance with isothermal amplification experiments using Bst and Bsu DNA polymerases and running melt curves that were used in some of the analysis, and Hannah Bott for assistance with sequencing.

## Funding

AV and JCM received funding from the Biotechnology and Biological Sciences Research Council (BBSRC) BB/Y007808/1.

## Footnotes

1 https://pubmed.ncbi.nlm.nih.gov/3285470/

## Notes

https://doi.org/10.5281/zenodo.24788608

https://doi.org/10.5281/zenodo.24769597

### Competing Interest Statement

The authors have declared no competing interest.

