## Supplementary Information for "Engineering Family-Specific scFv Inhibitors for Hot-Start Regulation of Family A and B DNA Polymerases"

### scFv sequences

**Signal peptide** **VH** **Gly/Ser linker** **VL** **Spacer** **His$_6$** **FLAG-like C-terminus**

A1 305 aa | Signal: 1–22 | VH: 23–142 | Linker: 143–159 | VL: 160–270 | Spacer: 271–275 | His$_6$: 276–281 | FLAG: 282–305

| | |
|---|---|
| 1–50 | MKYLLPTAAAGLLLLAAQPAMAQVQLVQSGAEVKKPGSSVKVSCKASGGT |
| 51–100 | FSSYAISWVRQAPGQGLEWMGGIIPIFGTANYAQKFQGRVTITADESTST |
| 101–150 | AYMELSSLRSEDTAVYYCASTKISRNPEVDYWGQGTLVTVSSLEGGGGSG |
| 151–200 | GGGSGGGASQSVLTQPPSASGTPGQRVTISCSGSSSNIGSNYVYWYQQLP |
| 201–250 | GTAPKLLIYRNNQRPSGVPDRFSGSKSGTSASLAISGLRSEDEADYYCAA |
| 251–300 | WDNSLNGPVFGGGTKLTVLGAAASAHHHHHHKLDYKDHDGDYKDHDIDYK |
| 301–305 | DDDDK |

A2 296 aa | Signal: 1–22 | VH: 23–136 | Linker: 137–153 | VL: 154–261 | Spacer: 262–266 | His$_6$: 267–272 | FLAG: 273–296

| | |
|---|---|
| 1–50 | MKYLLPTAAAGLLLLAAQPAMAQVQLVQSGAEVKKPGSSVKVSCKASGYT |
| 51–100 | FTGYYLHWMRQAPGQGLEWMGWINPNSGGTNYAPKFQGRVTITADKSTST |
| 101–150 | AYMELSSLRSEDTAVYYCASEAFDIWGQGTMVTVSSLEGGGGSGGGGSGG |
| 151–200 | GASDIQMTQSPSSLSASVGDRVTITCQASQDISNYLNWYQQKPGKAPKLL |
| 201–250 | IYDASNLETGVPSRFSGSGSGTDFTLTISSLQPEDFATYYCQQYNSYPLT |
| 251–296 | FGGGTKLEIKRAAASAHHHHHHKLDYKDHDGDYKDHDIDYKDDDDK |

A3 310 aa | Signal: 1–22 | VH: 23–146 | Linker: 147–163 | VL: 164–275 | Spacer: 276–280 | His$_6$: 281–286 | FLAG: 287–310

| | |
|---|---|
| 1–50 | MKYLLPTAAAGLLLLAAQPAMAQVQLVQSGAEVKKPGSSVKVSCKASGGT |
| 51–100 | FSSYAISWVRQAPGQGLEWMGGIIPIFGTANYAQKFQGRVTITADESTST |
| 101–150 | AYMELSSLRSEDTAVYYCARQKAYCGGDCYLEIDYWGQGTLVTVSSLEGG |
| 151–200 | GGSGGGGSGGGASNFMLTQPHSVSESPGKTVTISCTRSSGSIASNYVQWY |
| 201–250 | QQRPGSAPTTVIYEDNQRPSGVPDRFSGSIDSSSNSASLTISGLKTEDEA |
| 251–300 | DYYCQSYDSSNPVVFGGGTKLTVLGAAASAHHHHHHKLDYKDHDGDYKDH |
| 301–310 | DIDYKDDDDK |

A4 305 aa | Signal: 1–22 | VH: 23–145 | Linker: 146–162 | VL: 163–271 | Spacer: 272–275 | His$_6$: 276–281 | FLAG: 282–305

| | |
|---|---|
| 1–50 | MKYLLPTAAAGLLLLAAQPAMAEVQLVQSGAEVKKPGSSVKVSCKASGGT |
| 51–100 | FSSYAISWVRQAPGQGLEWMGIINPSGGSTSYAQKFQGRVTMTRDTSTST |
| 101–150 | VYMELSSLRSEDTAVYYCARAVFNRDTAMVHFDYWGQGTLVTVSSLEGGG |
| 151–200 | GSGGGGSGGGASSYELTQPPSVSVSPGQTAKITCSGDALPKQYAHWYQQK |
| 201–250 | PGQAPVLVIYKDSERPSGIPERFSGSSSGTTVTLTITGVQAEDEADYFCQ |
| 251–300 | SADISGSNRVFGGGTKVTVLGAASAHHHHHHKLDYKDHDGDYKDHDIDYK |
| 301–305 | DDDDK |

A5 305 aa | Signal: 1–22 | VH: 23–142 | Linker: 143–159 | VL: 160–270 | Spacer: 271–275 | $His_6$: 276–281 | FLAG: 282–305

| | |
|---|---|
| 1–50 | MKYLLPTAAAGLLLLAAQPAMAQVQLVQSGAEVKKPGASVKVSCKASGYT |
| 51–100 | FTSYAMHWVRQAPGQRLEWMGWINAGNGNTKYSQKFQGRVTITRDTSAST |
| 101–150 | AYMELSSLRSEDTAVYYCARDLDIVATPTGYWGQGTLVTVSSLEGGGGSG |
| 151–200 | GGGSGGGASQSALTQPPSASGTPGQRVTISCSGSSSNIGSNYVYWYQQLP |
| 201–250 | GTVPKLLIYGNNNRPSGVPDRFSGSKSGTSASLAIAGLQAEDEADYYCHS |
| 251–300 | YDNILSAGVFGGGTKLTVLGAAASAHHHHHHKLDYKDHDGDYKDHDIDYK |
| 301–305 | DDDDK |

A6 309 aa | Signal: 1–22 | VH: 23–146 | Linker: 147–163 | VL: 164–274 | Spacer: 275–279 | $His_6$: 280–285 | FLAG: 286–309

| | |
|---|---|
| 1–50 | MKYLLPTAAAGLLLLAAQPAMAQVQLVQSGAEVKKPGSSVKVSCKASGGT |
| 51–100 | FSSYAISWVRQAPGQGLEWMGGIIPIFGTANYAQKFQGRVTITADESTST |
| 101–150 | AYMELSSLRSEDTAVYYCARQKAYCGGDCYLEIDYWGQGTLVTVSSLEGG |
| 151–200 | GGSGGGGSGGGASQSELTQPPSASGTPGQRVTISCSGSSSNIGSNTVNWF |
| 201–250 | QHLPGTAPKLLIYSDSQRPSGVPDRFSGSKSGTSASLAISGLQSEDEADY |
| 251–300 | YCATWDDILNGPVFGGGTKLTVLGAAASAHHHHHHKLDYKDHDGDYKDHD |
| 301–309 | IDYKDDDDK |

B1 302 aa | Signal: 1–22 | VH: 23–139 | Linker: 140–156 | VL: 157–267 | Spacer: 268–272 | $His_6$: 273–278 | FLAG: 279–302

| | |
|---|---|
| 1–50 | MKYLLPTAAAGLLLLAAQPAMAEVQLVQSGAEVKKPGASVKVSCKVSGYT |
| 51–100 | LTELSMHWVRQAPGKGLEWMGGFDPEDGETIYAQKFQGRVTMTEDTSTDT |
| 101–150 | AYMELSSLRSEDTAVYYCAFDYYYGMDVWGQGTLVTVSSLEGGGGSGGGG |
| 151–200 | SGGGASQSELTQPPSASGTPGQRVTISCSGSSSNIGSNYVYWYQQLPGTA |
| 201–250 | PKLLIYRNNQRPSGVPDRFSGSKSGTSASLAISGLRSEDEADYYCAAWDD |
| 251–300 | SLSGVVFGGGTKVTVLGAAASAHHHHHHKLDYKDHDGDYKDHDIDYKDDD |
| 301–302 | DK |

B2 306 aa | Signal: 1–22 | VH: 23–150 | Linker: 151–166 | VL: 167–271 | Spacer: 272–276 | $His_6$: 277–282 | FLAG: 283–306

| | |
|---|---|
| 1–50 | MKYLLPTAAAGLLLLAAQPAMAEVQLVQSGAEVKKPGASVKVSCKVSAAS |
| 51–100 | YTAYVVTWVRQAPGKGLEWMGGVAVYASVNIYAQKFQGRVTMTEDTSTDT |
| 101–150 | AYMELSSLRSEDTAVYYCAKAVNYYATATHHAYYYYLEIWGQGTLVTVSS |
| 151–200 | GGGGSGGGGSGGGGASQSGLTQAPSVSVAPGKTAMITCVGNTVATFTIHW |
| 201–250 | YQQKPGQAPVLVIYEFEDRPSGIPERFSGSNSENTATLTISRVEAGDEAD |
| 251–300 | YYCQVWDSSSDHVFGGGTKLTVGAAAHHHHHHKLDYKDHDGDYKDHDIDY |
| 301–306 | KDDDDK |

B3 309 aa | Signal: 1–22 | VH: 23–146 | Linker: 147–164 | VL: 165–274 | Spacer: 275–279 | $His_6$: 280–285 | FLAG: 286–309

| | |
|---|---|
| 1–50 | MKYLLPTAAAGLLLLAAQPAMAEVQLVQSGAEVKKPGASVKVSCKVSGYT |
| 51–100 | LTELSMHWVRQAPGKGLEWMGGYEPDEDADIYAQKFQGRVTMTEDTSTDT |
| 101–150 | AYMELSSLRSEDTAVYYCAYEYYALEIWARASIVIWGQGTLVTVSSGGGG |
| 151–200 | SGGGGSGGGGSSASQSELTQPPSASGTPGQRVTISCSGSSSNIGSNYVYW |
| 201–250 | YQQLPGTAPKLLIYRNQQRPSGVPDRFSGSKSGTSASLAISGLRSEDEAD |
| 251–300 | YYCAAWDDSTFGPVFGGGTKLTVLGAAAAHHHHHHKLDYKDHDGDYKDHD |
| 301–309 | IDYKDDDDK |

B4 309 aa | Signal: 1–22 | VH: 23–150 | Linker: 151–167 | VL: 168–274 | Spacer: 275–279 | $His_6$: 280–285 | FLAG: 286–309

| | |
|---|---|
| 1–50 | MKYLLPTAAAGLLLLAAQPAMAQVQLVQSGAEVKKPGSSVKVSCKASGGT |
| 51–100 | FSGYAISWVRQAPGQGLEWMGGIIPIFGTANYAQKFQGRVTITADESTNT |
| 101–150 | VYMELSSLRSEDTAVYYCARAINYYGSGSHHPYYYYMDVWGQGTLVTVSS |
| 151–200 | LEGGGGSGGGGSGGGASQSGLTQAPSVSVAPGKTAMITCVGNSIGSYSVH |
| 201–250 | WYQQKPGQAPVLVIYYDYDRPSGIPERFSGSNSENTATLTISRVEAGDEA |
| 251–300 | DYYCQVWDSSSDHVFGGGTKLTVGAAASAHHHHHHKLDYKDHDGDYKDHD |
| 301–309 | IDYKDDDDK |

B5 302 aa | Signal: 1–22 | VH: 23–139 | Linker: 140–156 | VL: 157–267 | Spacer: 268–272 | $His_6$: 273–278 | FLAG: 279–302

| | |
|---|---|
| 1–50 | MKYLLPTAAAGLLLLAAQPAMAQVQLVESGGGLVQPGGSLRLSCAASGFT |
| 51–100 | FSSYAMSWVRQAPGKGLEWVSAISGSGGSTYYADSVKGRFTISRDNSKNT |
| 101–150 | LYLQMNSLRAEDTAVYYCAKDTNWGGDYWGQGTLVTVSSLEGGGGSGGGG |
| 151–200 | SGGGASQSVLTQPPSASGTPGQRVTISCSGGRSNIGSNYVYWYQKFPGTA |
| 201–250 | PKLLIFRDDQRPSGVPDRFSGSKSGTSASLAISGLRSEDEADYYCAAWDD |
| 251–300 | SLSGPVFGGGTKVTVLGAAASAHHHHHHKLDYKDHDGDYKDHDIDYKDDD |
| 301–302 | DK |

B6 305 aa | Signal: 1–22 | VH: 23–141 | Linker: 142–158 | VL: 159–270 | Spacer: 271–275 | $His_6$: 276–281 | FLAG: 282–305

| | |
|---|---|
| 1–50 | MKYLLPTAAAGLLLLAAQPAMAQVQLVESGGGVVQPGRSLRLSCAASGFT |
| 51–100 | FSSYGMHWVRQAPGKGLEWVAVISYDGSNKYYADSVKGRFTISRDNSKNT |
| 101–150 | LYLQMNSLRAEDTAVYYCAKDLPTTGGMDVWGQGTLVTVSSLEGGGGSGG |
| 151–200 | GGSGGGASNFMLTQPHSVSESPGQTVTISCTGSNGSIASNYLQWYQQRPG |
| 201–250 | SAPTTVIYEDKQRPSGVPERFSGSIDSPSNSASLTISGLKTEDEADYYCQ |
| 251–300 | SFNSRNHWVFGGGTKLTVLGAAASAHHHHHHKLDYKDHDGDYKDHDIDYK |
| 301–305 | DDDDK |

### Supplementary Tables

#### Table S1: Complete $K_D$ values (nM ± 95% CI)

Apparent binding affinities were determined by nonlinear regression to a 1:1 binding model using data from a single ELISA experiment, with three technical replicate wells per concentration. All fits had $R^2 \geq 0.97$. Values are reported as apparent $K_D$ (nM) ± 95% confidence interval from the fitted model.

***Table S1a: Apparent binding affinities of Family A scFvs for Family A DNA polymerases.***

| Clone | Bst (nM) | Taq (nM) | Bsu (nM) | KlenTaq1 (nM) |
|---|---|---|---|---|
| **A1** | 3.69 ± 0.28 | 1.75 ± 0.61 | 5.39 ± 0.87 | 4.11 ± 2.45 |
| **A2** | 2.35 ± 0.08 | 1.52 ± 0.24 | 4.56 ± 0.61 | 4.28 ± 0.21 |
| **A3** | 3.07 ± 0.44 | 1.56 ± 0.29 | 3.71 ± 0.17 | 4.46 ± 0.28 |
| **A4** | 2.55 ± 0.27 | 1.54 ± 0.06 | 5.39 ± 0.39 | 4.15 ± 0.46 |
| **A5** | 5.47 ± 0.76 | 1.40 ± 0.26 | 0.72 ± 0.08 | 1.47 ± 0.52 |
| **A6** | 0.13 ± 0.04 | 0.66 ± 0.07 | 0.10 ± 0.05 | 0.40 ± 0.34 |

***Table S1b: Apparent binding affinities of Family B scFvs for Family B DNA polymerases.***

| Clone | KOD (nM) | phi29 (nM) | DeepVent™ (nM) |
|---|---|---|---|
| **B1** | 1.34 ± 0.10 | 1.66 ± 0.39 | 2.39 ± 0.08 |
| **B2** | 1.71 ± 0.14 | 1.65 ± 0.42 | 3.49 ± 0.28 |
| **B3** | 1.69 ± 0.21 | 1.93 ± 0.56 | 4.12 ± 0.50 |
| **B4** | 1.44 ± 0.19 | 2.13 ± 1.16 | 2.49 ± 0.58 |
| **B5** | 2.23 ± 0.19 | 1.54 ± 0.07 | 2.08 ± 0.79 |
| **B6** | 1.51 ± 0.43 | 1.56 ± 1.22 | 4.54 ± 0.45 |

#### Table S2: Endpoint suppression values for isothermal amplification

Values are endpoint suppression (%) calculated relative to the no-scFv positive control following NTC subtraction. Values are reported as mean ± propagated technical SD from triplicate reaction wells. Suppression was calculated from the mean of the final five fluorescence measurements.

***Table S2a: Family A***

| Clone | Bst (%) | Taq (%) | Bsu (%) | KlenTaq1 (%) |
|---|---|---|---|---|
| A1 | 45.6 ± 4.1 | 71.2 ± 29.4 | 31.7 ± 19.1 | 47.4 ± 7.5 |
| A2 | 29.2 ± 8.9 | 92.2 ± 17.3 | 21.5 ± 22.6 | 54.3 ± 6.3 |
| A3 | 8.4 ± 5.6 | 20.0 ± 21.3 | 22.3 ± 15.9 | 42.2 ± 16.4 |
| A4 | 13.9 ± 5.0 | 77.7 ± 9.4 | 21.0 ± 19.1 | 40.1 ± 9.7 |
| A5 | 83.4 ± 1.4 | 42.2 ± 21.6 | 23.3 ± 14.3 | 47.2 ± 3.2 |
| A6 | 13.4 ± 7.2 | 40.7 ± 7.0 | 26.6 ± 16.1 | 36.7 ± 4.9 |

***Table S2b: Family B***

| Clone | KOD (%) | phi29 (%) | DeepVent™ (%) |
|---|---|---|---|
| B1 | 37.7 ± 8.2 | 24.3 ± 6.0 | 73.7 ± 1.6 |
| B2 | 50.5 ± 9.1 | 40.1 ± 14.5 | 38.0 ± 17.3 |
| B3 | 42.0 ± 7.2 | 25.8 ± 13.8 | 62.0 ± 15.5 |
| B4 | 31.0 ± 8.2 | 22.5 ± 14.1 | 22.3 ± 4.7 |
| B5 | 19.3 ± 6.0 | 35.1 ± 12.5 | 53.6 ± 13.9 |
| B6 | 23.2 ± 6.1 | 21.6 ± 12.7 | 18.3 ± 12.2 |

**Table S3: Endpoint suppression of each polymerase by non-cognate scFvs from the opposite family.**

*Each polymerase was assayed at 40 °C against two non-cognate scFvs selected against the opposite family's epitope, tested alone and in combination with a cognate clone, at the same working concentration used throughout (~833 nM final). Percentage suppression was calculated relative to the no-scFv positive control after subtraction of the no-template control. Cognate controls shown here are from the cross-reactivity dataset rather than copied from the primary inhibition screen in Supplementary Table S2. Values are mean ± SD (n = 3 technical wells). Negative suppression indicates greater NTC-corrected fluorescence in the scFv-containing reaction than in its no-scFv control.*

***Table S3a: Family A polymerases. Cognate clones are Family A (motif A epitope); non-cognate clones are Family B (motif C epitope).***

| Polymerase | A5 | A1 | Non-cognate 1 | Non-cognate 2 | A5 + non-cognate | A1 + non-cognate |
|---|---|---|---|---|---|---|
| **Taq** | 42.2 ± 21.5 | 71.2 ± 29.2 | −19.4 ± 11.3 | −3.2 ± 9.8 | −5.8 ± 10.0 | 34.6 ± 6.2 |
| **KlenTaq1** | 47.2 ± 3.2 | 47.4 ± 7.5 | 10.3 ± 5.3 | 14.3 ± 5.0 | 46.8 ± 3.1 | 29.3 ± 4.1 |
| **Bst** | 83.4 ± 1.1 | 45.6 ± 4.0 | 21.0 ± 4.4 | 47.1 ± 2.9 | 93.9 ± 0.3 | 33.6 ± 4.9 |
| **Bsu** | 23.3 ± 14.2 | 31.7 ± 19.0 | −12.2 ± 29.8 | −66.8 ± 30.8 | 4.0 ± 17.8 | 23.2 ± 18.7 |

***Table S3b: Family B polymerases. Cognate clones are Family B (motif C epitope); non-cognate clones are Family A (motif A epitope). Cognate 1 and Cognate 2 correspond to B2 and B1 for KOD, B1 and B3 for DeepVent™, and B2 and B1 for phi29, respectively; combination columns follow the same order.***

| Polymerase | B2 | B3 | Non-cognate 1 | Non-cognate 2 | B2 + non-cognate | B3 + non-cognate |
|---|---|---|---|---|---|---|

| | | | | | | |
|---|---|---|---|---|---|---|
| **KOD** | 50.5 ± 9.0 | 37.7 ± 8.2 | 17.1 ± 4.5 | 32.5 ± 9.4 | 26.4 ± 8.6 | −1.0 ± 25.8 |
| **DeepVent™** | 73.7 ± 1.6 | 62.0 ± 15.5 | −65.5 ± 8.3 | −1.4 ± 32.3 | 74.3 ± 2.9 | 56.1 ± 2.2 |
| **phi29** | 31.8 ± 3.2 | 24.3 ± 6.0 | −8.1 ± 12.8 | 8.4 ± 14.8 | −6.5 ± 18.9 | 22.1 ± 3.6 |

**Table S4: Cycle-threshold ($C_t$) values for the qPCR hot-start assay.** Each scFv clone was pre-incubated with its cognate polymerase and assayed against a four-point, ten-fold dilution series of synthetic SARS-CoV-2 N1 template (200,000 to 200 copies per reaction). The no-scFv positive control is shown for each enzyme. Ct values were determined by linear interpolation of Savitzky-Golay smoothed amplification curves using a dynamic 10% threshold applied per curve. Ct values are reported as the mean of individual measurements retained after quality control across three independent experiments, each comprising three technical replicates per condition. n.d. = not detected within the cycle window.

***Table S4a: Taq***

| Clone | $C_t$ 200k | $C_t$ 20k | $C_t$ 2k | $C_t$ 200 |
|---|---|---|---|---|
| A1 | 21.43 | 25.82 | 28.56 | 32.69 |
| A2 | 21.21 | 25.16 | 31.37 | 33.33 |
| A3 | 22.18 | 26.69 | 31.84 | 33.21 |
| A4 | 21.02 | 25.43 | 30.99 | 33.14 |
| A5 | 21.30 | 25.48 | 30.94 | 33.60 |
| A6 | 21.34 | 25.56 | 31.40 | 33.42 |
| Positive | 23.23 | 26.50 | 31.23 | 35.13 |

***Table S4b: KlenTaq1***

| Clone | $C_t$ 200k | $C_t$ 20k | $C_t$ 2k | $C_t$ 200 |
|---|---|---|---|---|
| A1 | 25.42 | 32.56 | 38.23 | n.d. |
| A2 | 24.66 | 29.11 | 28.83 | 39.05 |
| A3 | 23.18 | 30.62 | 34.33 | 40.83 |
| A4 | 24.37 | 29.39 | n.d. | 37.20 |
| A5 | 31.17 | 34.86 | 38.52 | 29.52 |
| A6 | 25.39 | 32.54 | 38.10 | 40.31 |
| Positive | 25.35 | 32.49 | 39.41 | n.d. |

***Table S4c: KOD***

| Clone | $C_t$ 200k | $C_t$ 20k | $C_t$ 2k | $C_t$ 200 |
|---|---|---|---|---|
| B1 | 23.77 | 29.15 | 24.50 | 38.69 |
| B2 | 23.29 | 26.03 | 28.30 | 30.98 |
| B3 | 32.98 | 37.13 | 37.42 | 38.62 |
| B4 | 27.33 | 31.83 | 33.09 | 39.13 |
| B5 | 31.34 | 34.36 | 37.39 | 35.16 |
| B6 | 30.36 | 32.95 | 34.90 | 38.15 |
| Positive | 31.37 | 32.99 | 33.97 | 38.62 |

***Table S4d: DeepVent™***

| Clone | $C_t$ 200k | $C_t$ 20k | $C_t$ 2k | $C_t$ 200 |
|---|---|---|---|---|
| B1 | 23.42 | 27.60 | 31.26 | 35.01 |
| B2 | 33.28 | 35.29 | 34.50 | 35.16 |
| B3 | 27.29 | 30.54 | 31.83 | 34.93 |
| B4 | 35.81 | 38.60 | 39.57 | 35.05 |
| B5 | 31.77 | 35.08 | 38.03 | 40.71 |
| B6 | 32.16 | 35.36 | 38.19 | 42.34 |
| Positive | 35.65 | 37.88 | 41.75 | 42.06 |

**Table S5: $\Delta C_t$ values (positive control − clone) and dilution-series span.** Calculated from Supplementary Table S4. Positive $\Delta C_t$ values indicate that the scFv-treated reaction crossed threshold earlier than the no-scFv control and therefore represent the hot-start benefit; negative values indicate a later crossing. Span = $C_t$ at 200 copies − $C_t$ at 200,000 copies; approximately 10 cycles is expected for a ten-fold dilution series amplifying at full efficiency, and values substantially below 10 indicate loss of template proportionality. n.d. = clone not detected at that input; n.a. = not applicable because the positive control was not detected at that input.

***Table S5a: Taq*** (positive-control span 11.90 cycles)

| Clone | $\Delta C_t$ 200k | $\Delta C_t$ 20k | $\Delta C_t$ 2k | $\Delta C_t$ 200 | Mean $\Delta C_t$ | 3-log span |
|---|---|---|---|---|---|---|
| A1 | +1.80 | +0.68 | +2.67 | +2.44 | +1.90 | 11.26 |
| A2 | +2.02 | +1.34 | -0.14 | +1.80 | +1.26 | 12.12 |
| A3 | +1.05 | -0.19 | -0.61 | +1.92 | +0.54 | 11.03 |
| A4 | +2.21 | +1.07 | +0.24 | +1.99 | +1.38 | 12.12 |
| A5 | +1.93 | +1.02 | +0.29 | +1.53 | +1.19 | 12.30 |
| A6 | +1.89 | +0.94 | -0.17 | +1.71 | +1.09 | 12.08 |

***Table S5b: KlenTaq1*** (positive-control span n.d. cycles)

| Clone | $\Delta C_t$ 200k | $\Delta C_t$ 20k | $\Delta C_t$ 2k | $\Delta C_t$ 200 | Mean $\Delta C_t$ | 3-log span |
|---|---|---|---|---|---|---|
| A1 | -0.07 | -0.07 | +1.18 | n.a. | +0.35 | n.d. |
| A2 | +0.69 | +3.38 | +10.58 | n.a. | +4.88 | 14.39 |
| A3 | +2.17 | +1.87 | +5.08 | n.a. | +3.04 | 17.65 |
| A4 | +0.98 | +3.10 | n.d. | n.a. | +2.04 | 12.83 |
| A5 | -5.82 | -2.37 | +0.89 | n.a. | -2.43 | -1.65 |
| A6 | -0.04 | -0.05 | +1.31 | n.a. | +0.41 | 14.92 |

***Table S5c: KOD*** (positive-control span 7.25 cycles)

| Clone | $\Delta C_t$ 200k | $\Delta C_t$ 20k | $\Delta C_t$ 2k | $\Delta C_t$ 200 | Mean $\Delta C_t$ | 3-log span |
|---|---|---|---|---|---|---|
| B1 | +7.60 | +3.84 | +9.47 | -0.07 | +5.21 | 14.92 |
| B2 | +8.08 | +6.96 | +5.67 | +7.64 | +7.09 | 7.69 |
| B3 | -1.61 | -4.14 | -3.45 | +0.00 | -2.30 | 5.64 |
| B4 | +4.04 | +1.16 | +0.88 | -0.51 | +1.39 | 11.80 |

| | | | | | | |
|---|---|---|---|---|---|---|
| B5 | +0.03 | -1.37 | -3.42 | +3.46 | -0.32 | 3.82 |
| B6 | +1.01 | +0.04 | -0.93 | +0.47 | +0.15 | 7.79 |

***Table S5d: DeepVent™*** (positive-control span 6.41 cycles)

| Clone | $\Delta C_t$ 200k | $\Delta C_t$ 20k | $\Delta C_t$ 2k | $\Delta C_t$ 200 | Mean $\Delta C_t$ | 3-log span |
|---|---|---|---|---|---|---|
| B1 | +12.23 | +10.28 | +10.49 | +7.05 | +10.01 | 11.59 |
| B2 | +2.37 | +2.59 | +7.25 | +6.90 | +4.78 | 1.88 |
| B3 | +8.36 | +7.34 | +9.92 | +7.13 | +8.19 | 7.64 |
| B4 | -0.16 | -0.72 | +2.18 | +7.01 | +2.08 | -0.76 |
| B5 | +3.88 | +2.80 | +3.72 | +1.35 | +2.94 | 8.94 |
| B6 | +3.49 | +2.52 | +3.56 | -0.28 | +2.32 | 10.18 |

**Table S6: Melting temperatures ($T_m$, °C) of qPCR products.** Melt profiles were acquired from 60–95 °C following amplification at high template input (2,000,000 copies per reaction). $\Delta T_m$ = clone $T_m$ − positive-control $T_m$. A single melt peak was observed in every reaction. Melt analysis was not performed at limiting template, where primer-dimer products predominate and confound interpretation.

| Clone | Taq $T_m$ | Taq $\Delta T_m$ | KlenTaq1 $T_m$ | KlenTaq1 $\Delta T_m$ | KOD $T_m$ | KOD $\Delta T_m$ | DeepVent™ $T_m$ | DeepVent™ $\Delta T_m$ |
|---|---|---|---|---|---|---|---|---|
| A1 / B1 | 80.29 | +0.00 | 76.19 | +0.00 | 79.15 | -0.62 | 80.85 | +4.04 |
| A2 / B2 | 80.39 | +0.10 | 76.81 | +0.62 | 80.81 | +1.04 | 80.85 | +4.04 |
| A3 / B3 | 80.19 | -0.10 | 76.50 | +0.31 | 80.29 | +0.52 | 80.54 | +3.73 |
| A4 / B4 | 80.39 | +0.10 | 76.19 | +0.00 | 80.39 | +0.62 | 79.92 | +3.11 |
| A5 / B5 | 80.29 | +0.00 | 76.81 | +0.62 | 80.29 | +0.52 | 79.92 | +3.11 |
| A6 / B6 | 80.81 | +0.52 | 76.50 | +0.31 | 80.91 | +1.14 | 79.92 | +3.11 |
| Positive control | 80.29 | — | 76.19 | — | 79.77 | — | 76.81 | — |

**Table S7. Apparent thermal transitions of scFvs, DNA polymerases, and scFv–polymerase complexes measured by nanoDSF.** Apparent transition temperatures were derived from normalized 350/330-nm fluorescence-ratio profiles obtained by nanoDSF.

***Table S7A.*** *Apparent thermal transitions of functionally selected scFv–polymerase pairs shown in Figure 5*

| Polymerase | Selected scFv | Free scFv transition (°C) | Polymerase alone (°C) | scFv + polymerase (°C) | Transition width (°C) | Resolved transitions |
|---|---|---|---|---|---|---|
| Taq | A2 | 63.4 ± 0.5 | 68.3 ± 0.6 | 71.0 ± 1.1 | 23.3 ± 3.1 | 1 |
| KlenTaq1 | A2 | 63.4 ± 0.5 | 79.3 ± 0.9 | 72.7 ± 2.9 | 23.9 ± 1.4 | 1 |
| Bst | A5 | 60.4 ± 0.5 | 60.8 ± 0.3 | 70.0 ± 4.2 | 5.6 ± 1.1 | 1 |
| Bsu | A6 | 58.6 ± 0.5 | 75.5 ± 0.8 | 75.7 ± 0.7 | 11.5 ± 0.0 | 2 |
| KOD | B2 | 57.2 ± 0.6 | Not resolved | 74.3 ± 4.5 | 27.2 ± 1.6 | 1 |
| DeepVent™ | B1 | 59.9 ± 0.4 | Not resolved | 68.4 ± 5.7 | 23.8 ± 2.8 | 1 |
| phi29 | B2 | 57.2 ± 0.6 | 64.7 ± 0.4 | 72.9 ± 5.8 | 13.7 ± 1.1 | 1 |

*Note. Values are reported as mean ± SD from accepted replicate measurements ($n = 5$ unless otherwise indicated). Values are apparent thermal transitions derived from normalized nanoDSF profiles. Transition width is retained as an indication of transition sharpness. For broad or non-two-state profiles, the apparent transition should not be interpreted as a precise thermodynamic melting temperature.*

***Table S7B. Complete apparent thermal transition data***

| Polymerase / condition | Sample | Apparent transition (°C) | Transition width (°C) | Resolved transitions |
|---|---|---|---|---|
| **Taq** | enzyme alone | 68.3 ± 0.6 | 27.3 ± 0.2 | 2 |
| Taq | A1 | 71.5 ± 0.5 | 22.8 ± 3.3 | 1 |
| Taq | A2 | 71.0 ± 1.1 | 23.3 ± 3.1 | 1 |
| Taq | A3 | 71.8 ± 0.7 | 23.2 ± 0.8 | 1 |
| Taq | A4 | 71.4 ± 0.2 | 21.4 ± 0.6 | 1 |
| Taq | A5 | 71.0 ± 1.5 | 25.0 ± 0.5 | 1 |
| Taq | A6 | 72.0 ± 1.9 | 21.3 ± 3.4 | 1 |
| **KlenTaq1** | enzyme alone | 79.3 ± 0.9 | 4.5 ± 0.0 | 1 |
| KlenTaq1 | A1 | — | — | 1 |
| KlenTaq1 | A2 | 72.7 ± 2.9 | 23.9 ± 1.4 | 1 |
| KlenTaq1 | A3 | — | — | 1 |
| KlenTaq1 | A4 | 73.6 ± 1.6 | 24.8 ± 3.7 | 2 |
| KlenTaq1 | A5 | 61.9 ± 5.0 | 13.7 ± 2.7 | 1 |
| KlenTaq1 | A6 | 63.3 ± 4.6 | 17.0 ± 0.8 | 1 |
| **Bst** | enzyme alone | 60.8 ± 0.3 | 7.7 ± 0.1 | 1 |
| Bst | A1 | 68.1 ± 1.5 | 6.0 ± 0.4 | 1 |
| Bst | A2 | 68.1 ± 0.4 | 3.9 ± 0.1 | 1 |
| Bst | A3 | 68.5 ± 0.8 | 4.1 ± 0.0 | 1 |
| Bst | A4 | 69.6 ± 7.0 | 6.2 ± 0.2 | 1 |
| Bst | A5 | 70.0 ± 4.2 | 5.6 ± 1.1 | 1 |
| Bst | A6 | 71.7 ± 5.9 | 6.5 ± 0.9 | 1 |
| **Bsu** | enzyme alone | 75.5 ± 0.8 | 11.3 ± 0.1 | 2 |
| Bsu | A1 | — | — | 2 |
| Bsu | A2 | — | — | 1 |
| Bsu | A3 | 69.7 ± 1.5 | 8.5 ± 0.3 | 1 |
| Bsu | A4 | 75.5 ± 0.2 | 11.3 ± 0.1 | 2 |
| Bsu | A5 | 69.8 ± 3.9 | 7.3 ± 1.2 | 1 |
| Bsu | A6 | 75.7 ± 0.7 | 11.5 ± 0.0 | 2 |
| **KOD** | B1 | 85.2 ± 9.4 | 29.2 ± 3.9 | 2 |
| KOD | B2 | 74.3 ± 4.5 | 27.2 ± 1.6 | 1 |
| KOD | B3 | 81.0 ± 4.1 | 27.2 ± 3.7 | 1 |
| KOD | B4 | 73.0 ± 4.6 | 24.4 ± 3.3 | 1 |
| KOD | B5 | 72.6 ± 9.6 | 25.6 ± 1.6 | 1 |
| KOD | B6 | 73.6 ± 9.7 | 27.0 ± 2.3 | 1 |
| **DeepVent™** | B1 | 68.4 ± 5.7 | 23.8 ± 2.8 | 1 |
| DeepVent™ | B2 | 67.1 ± 3.4 | 23.5 ± 2.7 | 1 |
| DeepVent™ | B3 | 66.3 ± 5.7 | 26.7 ± 3.2 | 1 |
| DeepVent™ | B4 | 66.4 ± 3.9 | 23.3 ± 3.3 | 1 |

| Polymerase / condition | Sample | Apparent transition (°C) | Transition width (°C) | Resolved transitions |
|---|---|---|---|---|
| DeepVent™ | B5 | 67.1 ± 5.0 | 26.0 ± 1.5 | 1 |
| DeepVent™ | B6 | 66.2 ± 8.5 | 25.4 ± 2.8 | 1 |
| **phi29** | enzyme alone | 64.7 ± 0.4 | 15.5 ± 0.1 | 1 |
| phi29 | B1 | 72.7 ± 5.6 | 6.9 ± 1.2 | 1 |
| phi29 | B2 | 72.9 ± 5.8 | 13.7 ± 1.1 | 1 |
| phi29 | B3 | 73.0 ± 5.8 | 7.0 ± 0.7 | 1 |
| phi29 | B4 | 73.2 ± 2.7 | 6.8 ± 1.3 | 1 |
| phi29 | B5 | 72.9 ± 2.9 | 6.9 ± 0.4 | 1 |
| phi29 | B6 | 71.8 ± 5.3 | 10.6 ± 1.1 | 1 |
| **none (free scFv)** | A1 | 55.1 ± 0.3 | 20.4 ± 2.0 | 2 |
| none (free scFv) | A2 | 63.4 ± 0.5 | 8.0 ± 0.8 | 1 |
| none (free scFv) | A3 | 63.1 ± 0.7 | 12.9 ± 1.4 | 1 |
| none (free scFv) | A4 | 60.9 ± 0.6 | 8.0 ± 0.5 | 1 |
| none (free scFv) | A5 | 60.4 ± 0.5 | 8.1 ± 1.0 | 1 |
| none (free scFv) | A6 | 58.6 ± 0.5 | 8.3 ± 0.4 | 1 |
| none (free scFv) | B1 | 59.9 ± 0.4 | 8.2 ± 1.2 | 1 |
| none (free scFv) | B2 | 57.2 ± 0.6 | 8.0 ± 0.8 | 1 |
| none (free scFv) | B3 | 56.2 ± 0.3 | 8.4 ± 1.1 | 1 |
| none (free scFv) | B4 | 60.7 ± 0.4 | 8.5 ± 0.7 | 1 |
| none (free scFv) | B5 | 58.5 ± 0.6 | 8.2 ± 0.5 | 1 |
| none (free scFv) | B6 | 62.0 ± 0.7 | 7.8 ± 0.9 | 1 |

*Note. Values are reported as mean ± SD from accepted replicate measurements ($n = 5$ unless otherwise indicated). “Apparent transition” is used throughout because several profiles, particularly Taq-, KOD- and DeepVent™-containing samples, were broad and non-two-state. Transition width provides a simple descriptor of this breadth. The “Resolved transitions” column reports the number of distinguishable thermal features in the analyzed profile.*

**Supplementary Table S8: CDC primer and template sequences**

| Oligonucleotide | Sequence (5′ → 3′) |
|---|---|
| **N1 Forward** | GACCCCAAAATCAGCGAAAT |
| **N1 Reverse** | TCTGGTTACTGCCAGTTGAATCTG |
| **N1 Probe** | /FAM/ACCCCGCAT/ZEN/TACGTTTGGTGGACC/IABkFQ/ |
| **N1 Template** | GGACCCCAAAATCAGCGAAATGCACCCCGCATTACGTTTGGTG<br>GACCCTCAGATTCAACTGGCAGTAACCAGAATGG |

### Supplementary Figures

**Figure S1**: **Biopanning workflow for isolation of family-specific scFvs.** Schematic overview of peptide-directed phage-display biopanning against biotinylated Family A and Family B polymerase epitopes, followed by enrichment, screening of peptide-reactive clones, sequencing, and recombinant expression of selected scFvs.

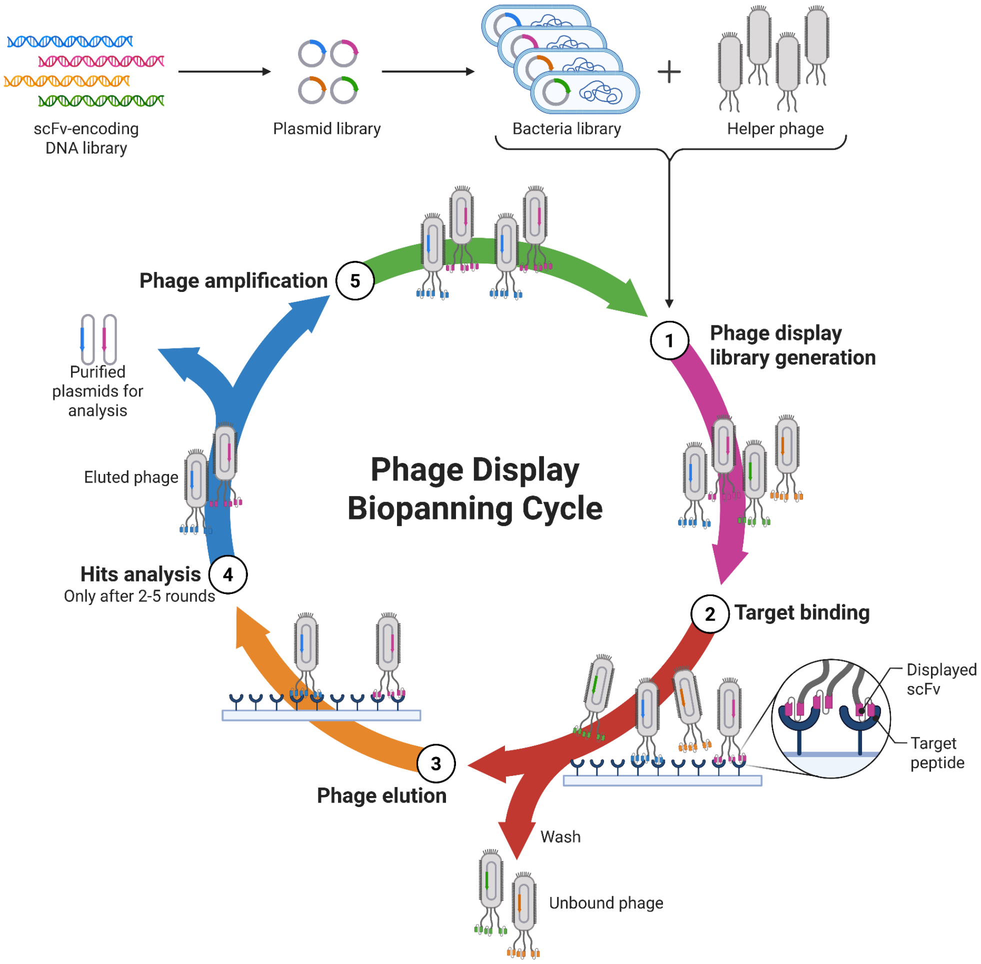

**Figure S2**: **Structural location of the Family A Motif A epitope in Taq DNA polymerase.** Structure of Taq DNA polymerase (PDB: 1TAQ) with polymerase subdomains colour-coded. The Motif A epitope is highlighted, with the catalytic Asp610 shown as sticks.

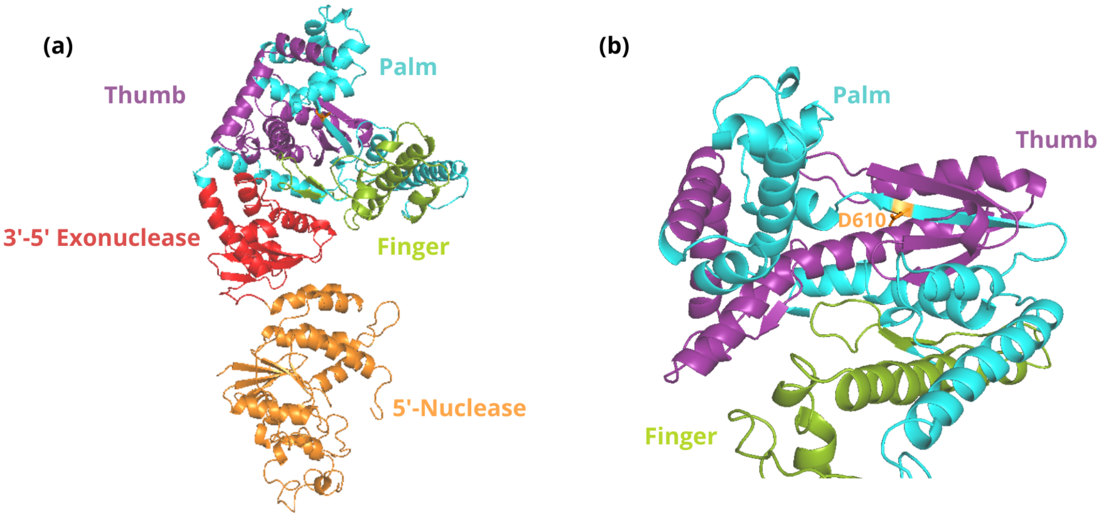

**Figure S3**: **Structural location of the Family B Motif C epitope in KOD DNA polymerase.** Structure of KOD DNA polymerase (PDB: 4K8Z) with polymerase subdomains colour-coded. The Motif C Asp-Thr-Asp (DTD) region is highlighted, with the catalytic Asp540 and Asp542 residues shown as sticks.

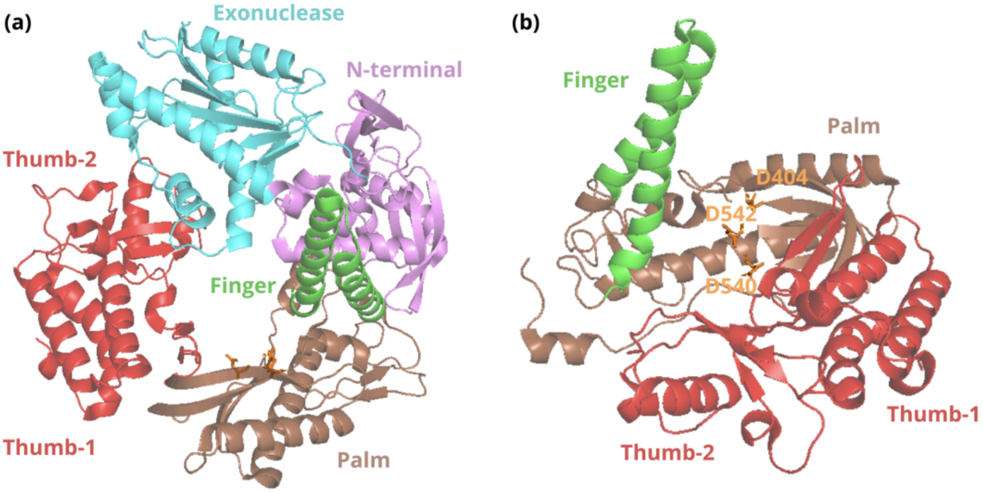

**Figure S4. Raw and NTC-subtracted real-time fluorescence traces underlying endpoint suppression measurements.** Family A polymerases (Taq, KlenTaq1, Bst and Bsu) and Family B polymerases (KOD, DeepVent™ and phi29) were assayed in the presence of their cognate scFv panels under isothermal conditions. For each polymerase, left panels show the raw fluorescence signal (RFU) and right panels show the corresponding NTC-subtracted signal (ΔRFU). Solid traces represent the mean of three technical replicate wells and shaded regions represent SD. The no-scFv positive control is shown in black and the NTC as a dashed grey line. NTC-subtracted traces were used to calculate the endpoint suppression values presented in Figure 3 and Supplementary Table S2.

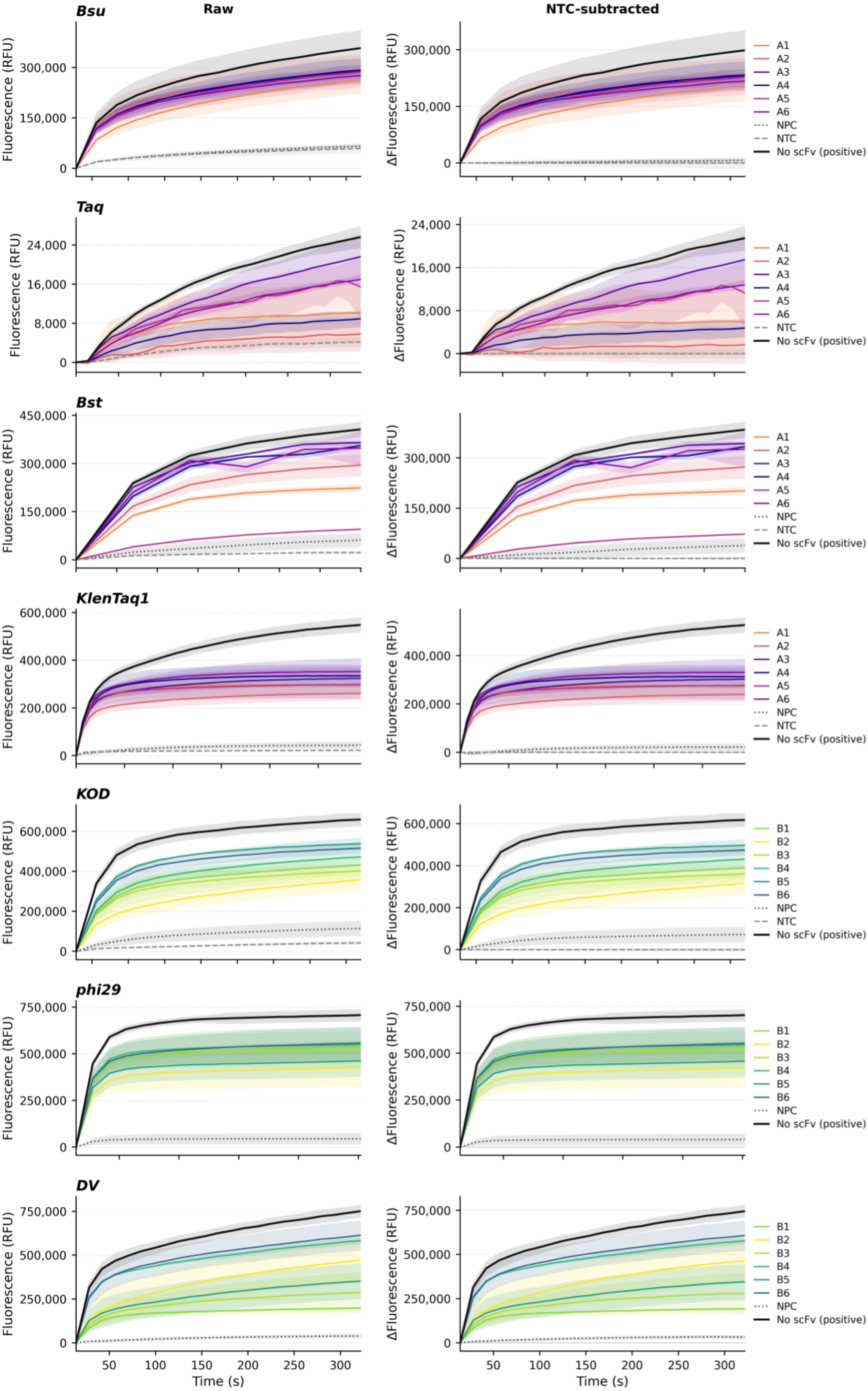

Raw
NTC-subtracted
Bsu
Fluorescence (RFU)
300,000
150,000
0
ΔFluorescence (RFU)
300,000
150,000
0
A1
A2
A3
A4
A5
A6
NPC
NTC
No scFv (positive)
Taq
Fluorescence (RFU)
24,000
16,000
8,000
0
ΔFluorescence (RFU)
24,000
16,000
8,000
0
A1
A2
A3
A4
A5
A6
NTC
No scFv (positive)
Bst
Fluorescence (RFU)
450,000
300,000
150,000
0
ΔFluorescence (RFU)
300,000
150,000
0
A1
A2
A3
A4
A5
A6
NPC
NTC
No scFv (positive)
KlenTaq1
Fluorescence (RFU)
600,000
400,000
200,000
0
ΔFluorescence (RFU)
400,000
200,000
0
A1
A2
A3
A4
A5
A6
NPC
NTC
No scFv (positive)
KOD
Fluorescence (RFU)
600,000
400,000
200,000
0
ΔFluorescence (RFU)
600,000
400,000
200,000
0
B1
B2
B3
B4
B5
B6
NPC
NTC
No scFv (positive)
phi29
Fluorescence (RFU)
750,000
500,000
250,000
0
ΔFluorescence (RFU)
750,000
500,000
250,000
0
B1
B2
B3
B4
B5
B6
NPC
No scFv (positive)
DV
Fluorescence (RFU)
750,000
500,000
250,000
0
50 100 150 200 250 300
Time (s)
ΔFluorescence (RFU)
750,000
500,000
250,000
0
50 100 150 200 250 300
Time (s)
B1
B2
B3
B4
B5
B6
NPC
No scFv (positive)

**Figure S5.** Cross-reactivity of family-specific scFvs against non-cognate DNA polymerases. Family A polymerases (Taq, KlenTaq1, Bst, and Bsu) were tested with scFvs selected against the Family B epitope, whereas Family B polymerases (KOD, DeepVent™, and phi29) were tested with scFvs selected against the Family A epitope. Non-cognate scFvs were assayed alone and in combination with the indicated cognate scFv at the same working concentration used throughout (~833 nM final) at 40 °C. Endpoint suppression was calculated relative to the no-scFv positive control after subtraction of the no-template control. Cognate values are shown for comparison with the corresponding non-cognate conditions. Values are mean ± SD (n = 3).

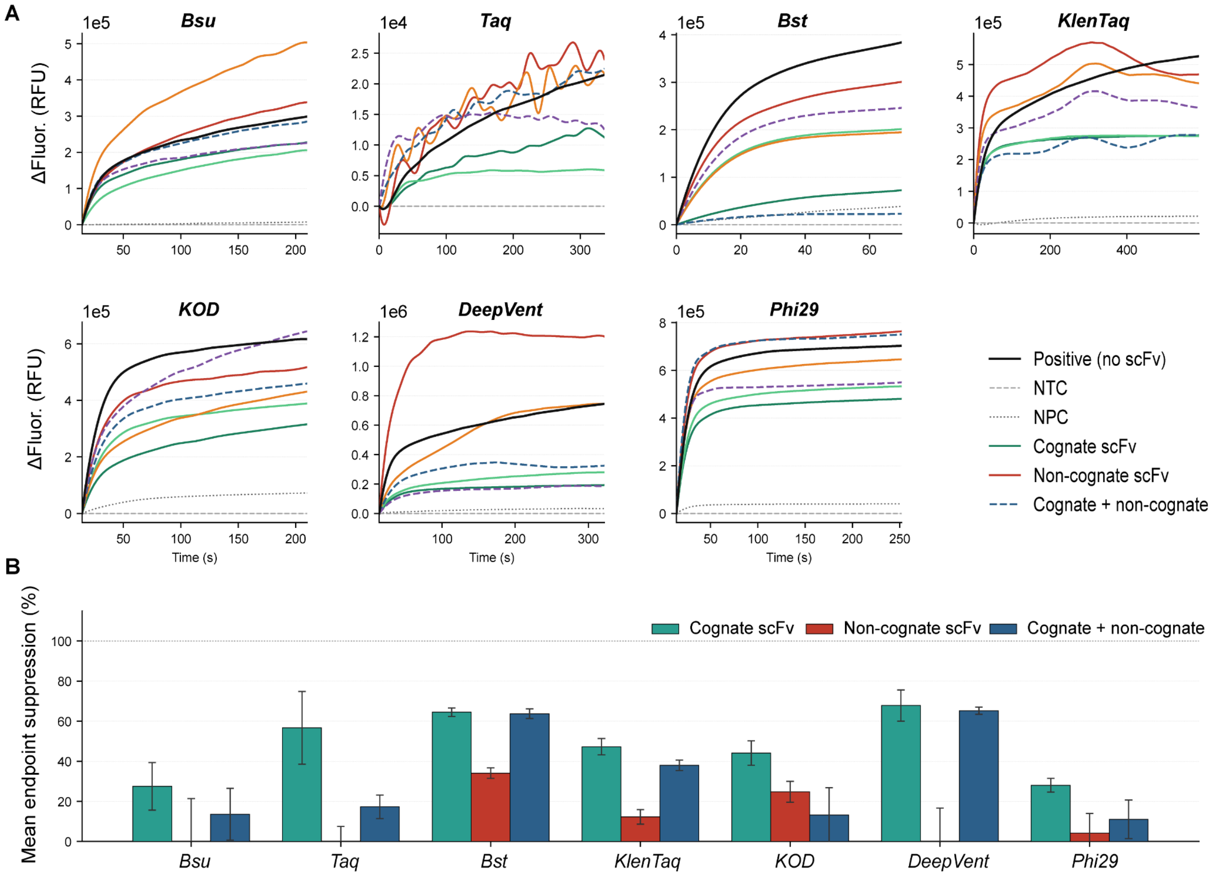

**Figure S6**: Full melt curve analysis (−d(Fluorescence)/dT) for Taq, KlenTaq1, KOD, and DeepVent™. All scFv clones (coloured) and positive control (grey). DeepVent™ positive control shows dominant peak at 76.8°C; all scFv-treated reactions at 79.9–80.9°C.

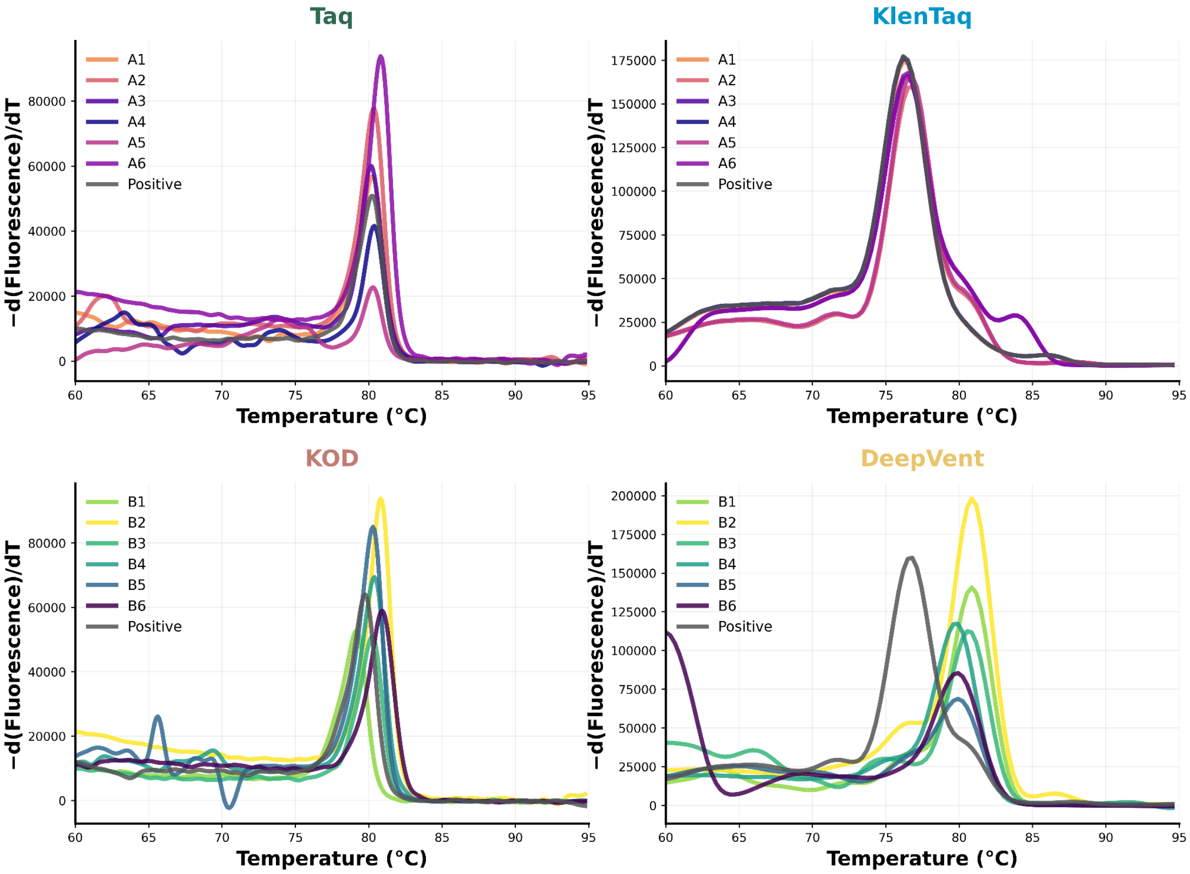

**Figure S7**. Complete nanoDSF thermal profiles across the scFv–polymerase panel. Normalized 350/330-nm fluorescence-ratio profiles are shown for all analyzable scFv–polymerase combinations: (A) Taq with A1–A6, (B) KlenTaq1 with A1–A6, (C) Bst with A1–A6, (D) Bsu with A1–A6, (E) KOD with B1–B6, (F) DeepVent™ with B1–B6, and (G) phi29 with B1–B6. (H) Thermal profiles of isolated A1–A6 and B1–B6 scFvs. Polymerase-alone controls are shown where a resolved profile was available. Curves represent averaged accepted measurements where replicate data was not corrupted (n=5); technically aberrant traces were excluded. Apparent transition temperatures and transition widths are reported in Supplementary Table S7.

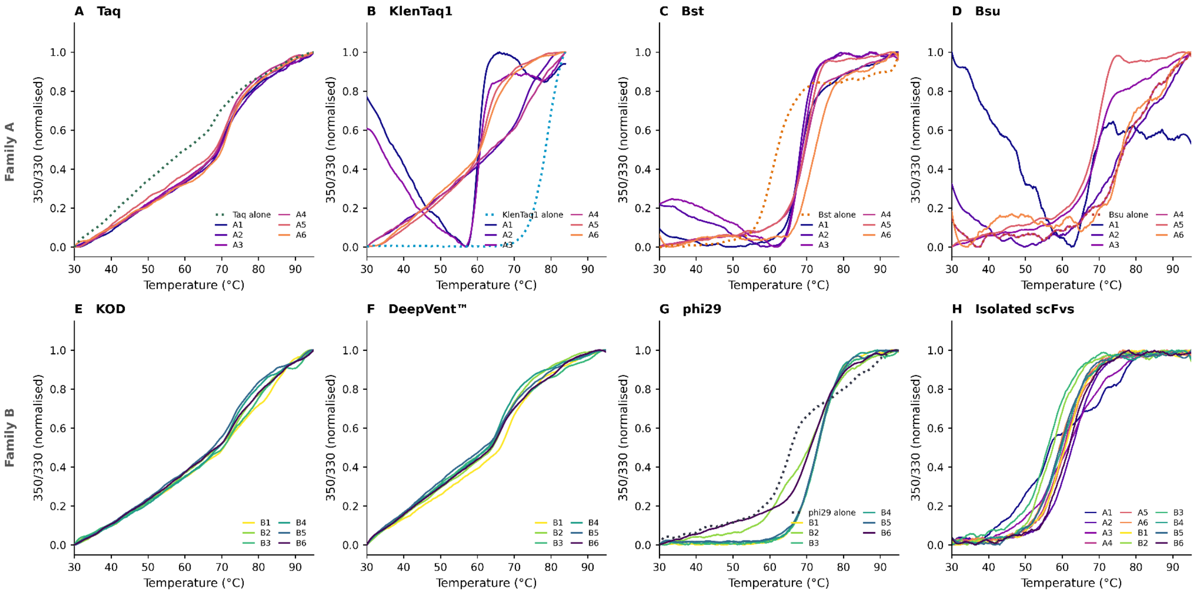
